# Resting-state functional connectivity in naturalistic psychedelic users

**DOI:** 10.64898/2026.12.02.770749

**Authors:** Karolina Finc, Iga Adamska-Stolarczyk, Aleksandra Domagalik, Paweł Orłowski, Michał Bola

**Affiliations:** Institute of Advanced Studies, Centre for Modern Interdisciplinary Technologies, Nicolaus Copernicus University in Toruń, Toruń, Poland; Department of Psychiatry, The Chinese University of Hong Kong, Hong Kong SAR, China; Centre for Brain Research, Jagiellonian University, Kraków, Poland; Center for Social and Affective Neuroscience, Linköping University, Linköping, Sweden

**Author notes:** Corresponding authors: Karolina Finc and Michał Bola.

## Abstract

Classic psychedelics acutely alter functional connectivity across large-scale brain networks. It is largely unknown whether people with a history of psychedelic use differ from non-users once the immediate effects have subsided. In a resting-state fMRI study, we compared 32 naturalistic users, who had taken classic psychedelics outside clinical or research settings at least ten times and had been asked to abstain for at least 30 days, with 32 non-users. In this preregistered analysis, we tested functional connectivity within and between large-scale networks, between five emotional-processing regions and their cortical and limbic targets, and between subcortical and sensorimotor regions. Three of these regions, the amygdala, medial prefrontal cortex and posterior cingulate cortex, showed moderately stronger connectivity with their targets in users. Differences in connectivity within and between large-scale networks did not reach significance, and Bayes factors were mostly inconclusive. For subcortical–sensorimotor connectivity, they gave moderate evidence against the increase seen in the acute state. Exploratory analyses found no significant differences in whole-brain topology and no association with lifetime psychedelic experience. Naturalistic psychedelic use may thus be associated with stronger connectivity of emotion-related regions rather than with the network-level changes of the acute state. The cross-sectional design cannot show whether this difference predates psychedelic use or results from it.

## I. INTRODUCTION

Classic psychedelics, including psilocybin, lysergic acid diethylamide (LSD), mescaline, and N,N-dimethyltryptamine (DMT), induce profound alterations in perception, cognition, emotion, and the experience of self (Nichols, 2016; Vollenweider & Preller, 2020). Alongside growing interest in their therapeutic potential (Dominiak et al., 2026), these substances have become valuable tools for investigating the neural mechanisms underlying conscious experience and the functional organisation of the human brain (Carhart-Harris et al., 2014; Roseman et al., 2014). Although their acute subjective and neurophysiological effects are relatively well characterised (Berkovitch et al., 2025; Girn et al., 2026; Vollenweider & Preller, 2020), an important question remains unresolved: whether psychedelic experiences are associated with enduring alterations in intrinsic brain function. This question is particularly relevant given evidence that psychological changes following psychedelic experiences can persist for weeks or months, including changes in mood, well-being, personality, and attitudes (Aday et al., 2020; MacLean et al., 2011). Whether such lasting psychological effects are accompanied by persistent changes in large-scale functional brain networks remains considerably less clear (Aday et al., 2020; Wójcik et al., 2026).

Resting-state functional magnetic resonance imaging (rs-fMRI) provides a means of investigating this question by characterising spontaneous correlations in blood-oxygen-level-dependent (BOLD) activity across distributed brain regions (Biswal et al., 1995; Fox & Raichle, 2007). These correlations, commonly referred to as functional connectivity, reveal the organisation of intrinsic brain networks involved in self-referential processing, cognitive control, emotional regulation, and sensorimotor integration (Smith et al., 2009; Yeo et al., 2011). Acute psychedelic administration has been associated with widespread alterations in this organisation, including changes in within-network coherence (Berkovitch et al., 2025; Carhart-Harris et al., 2012; Siegel et al., 2024), interactions between normally segregated networks (Berkovitch et al., 2025; Roseman et al., 2014; Tagliazucchi et al., 2016), and connectivity between cortical and subcortical regions (Preller et al., 2018). A recent mega-analysis by Girn et al. (2026) further characterised the functional connectivity signatures of the acute psychedelic state, providing a framework for examining whether comparable patterns are detectable outside the period of drug action. However, acute changes in functional connectivity cannot be assumed to persist after the pharmacological effects have subsided (Barrett et al., 2020; Siegel et al., 2024). Comparing people with a history of psychedelic use and non-users offers one way to examine whether the networks altered in the acute state also differ between these groups. One of the most extensively investigated neural systems in psychedelic research is the default mode network (DMN), a distributed network encompassing medial prefrontal, posterior cingulate, and lateral parietal regions (Buckner et al., 2008; Raichle et al., 2001). The DMN is implicated in internally directed cognition, autobiographical memory, and self-referential processing (Andrews-Hanna et al., 2010, 2014; Buckner et al., 2008), functions that are frequently altered during psychedelic experiences (Carhart-Harris et al., 2014). Acute psychedelic effects have been associated with changes in the functional integrity of this network, particularly in connectivity between its medial prefrontal and posterior components (Berkovitch et al., 2025; Carhart-Harris et al., 2012; Siegel et al., 2024). These observations have contributed to theoretical accounts linking psychedelic-induced changes in self-experience to altered coordination within large-scale associative networks (Carhart-Harris & Friston, 2019; Carhart-Harris et al., 2014, 2016; Tagliazucchi et al., 2016). Nevertheless, whether the functional organisation of the DMN differs in individuals with a history of repeated psychedelic use remains uncertain.

Beyond changes within the DMN, psychedelic-induced states have been associated with alterations in the functional relationships between networks supporting internally directed cognition, executive control, and the detection of salient information. In particular, interactions between the DMN, frontoparietal control network (CON), and salience/ventral attention network (SN) are relevant to the flexible coordination of cognitive and affective processes (Menon, 2011; Seeley et al., 2007; Vincent et al., 2008). Altered coupling between these systems may contribute to changes in attentional allocation, cognitive flexibility, and the integration of internally generated and externally driven information during psychedelic experiences (Roseman et al., 2014; Tagliazucchi et al., 2016). However, the extent to which these acute patterns are reflected in the intrinsic connectivity of individuals with previous psychedelic exposure remains unknown. If these patterns outlast drug action, users should differ from non-users in how the DMN is coupled with the control and salience networks.

A further question concerns neural systems involved in emotional processing. Psychedelic experiences are frequently accompanied by pronounced emotional responses (Griffiths et al., 2006; Kraehenmann et al., 2015; Moujaes et al., 2025; Mueller et al., 2017), and changes in emotional functioning are among the psychological outcomes reported to persist beyond the acute drug state (Aday et al., 2020; Barrett et al., 2020). Regions implicated in these processes include the amygdala, dorsal anterior cingulate cortex (dACC), dorsolateral prefrontal cortex (DLPFC), medial prefrontal cortex (mPFC), and posterior cingulate cortex (PCC) (Etkin et al., 2011; Ochsner & Gross, 2005; Phelps & LeDoux, 2005). These structures contribute to partially distinct but interacting functions, including emotional salience detection, cognitive control, affective evaluation, and the integration of emotional information with self-referential representations (Andrews-Hanna et al., 2010; Etkin et al., 2011; Ochsner & Gross, 2005). Importantly, their functional interactions extend beyond individual canonical resting-state networks, suggesting that a network-level analysis alone may overlook differences involving specific emotional-processing regions. Seed-based connectivity analyses can capture such differences by quantifying the functional coupling of these regions with anatomically defined cortical and limbic targets.

Recent findings also highlight the importance of interactions between subcortical structures and sensorimotor networks in the acute psychedelic state. In particular, the mega-analysis by Girn et al. (2026) identified alterations involving subcortical–sensorimotor coupling, extending the characterisation of psychedelic effects beyond higher-order associative networks. The caudate and putamen participate in cortico-striatal circuits involved in action selection, behavioural regulation, and the integration of cognitive and motor information (Haber & Knutson, 2010), whereas the thalamus plays a central role in coordinating communication between cortical and subcortical systems (Sherman, 2016). Alterations in the functional coupling of these structures with sensorimotor networks may therefore represent an additional component of psychedelic-induced changes in brain organisation (Girn et al., 2026; Preller et al., 2018; Tagliazucchi et al., 2016). Whether these alterations are restricted to the acute drug state or are also detectable in individuals with repeated psychedelic experience has not been established. Evidence for the absence of such differences would also be informative, as it would limit how large any connectivity differences associated with psychedelic use can be.

Despite increasing interest in the longer-term neural consequences of psychedelic use, the available evidence remains limited. Much of the neuroimaging literature has focused on acute drug administration (McCulloch et al., 2022a), whereas studies investigating brain function after the resolution of pharmacological effects are comparatively scarce (Barrett et al., 2020; McCulloch et al., 2022b; Pasquini et al., 2020; Sampedro et al., 2017; Siegel et al., 2024). Existing longitudinal investigations are also constrained by relatively small samples and heterogeneous experimental designs (Aday et al., 2020; Wójcik et al., 2026). Naturalistic users, who take psychedelics on their own outside clinical or research settings, provide another population in which to examine associations between repeated psychedelic exposure and brain function outside the acute state (Orłowski et al., 2026; Wójcik et al., 2026). However, cross-sectional comparisons cannot establish whether observed differences preceded psychedelic use, resulted from exposure, or reflect other characteristics associated with the decision to use psychedelics. Accordingly, findings from such studies must be interpreted as associations rather than evidence of lasting drug-induced neuroplasticity. A further methodological challenge is that resting-state functional connectivity estimates are sensitive to head motion (Ciric et al., 2017; Parkes et al., 2018; Power et al., 2012), preprocessing decisions (Botvinik-Nezer et al., 2020; Luppi et al., 2024; McCulloch et al., 2022a), and the definition of anatomical and functional regions (Luppi et al., 2024). These problems call for preregistered hypotheses, explicit motion-quality assessment, correction for multiple comparisons, and robustness analyses (McCulloch et al., 2022a).

The present study investigated resting-state functional connectivity in experienced naturalistic users of classic psychedelics and non-users using a preregistered secondary analysis of the fMRI dataset collected by Orłowski et al. (2026). Participants with a history of repeated psychedelic use had been instructed to abstain from classic psychedelics for at least 30 days before scanning, allowing functional connectivity to be examined well beyond the acute and sub-acute phases. We focused on four sets of hypotheses derived from the literature on psychedelic-related brain function. First, we examined within-network connectivity in the default mode subnetwork A (DN_A; Schaefer et al., 2018; Yeo et al., 2011), including functional coupling between medial prefrontal and posterior cingulate regions (H1). Second, we investigated connectivity between the DMN and the control and salience/ventral attention networks (H2). Third, we assessed seed-based functional connectivity between five regions implicated in emotional processing—the amygdala, dACC, DLPFC, mPFC, and PCC—and a predefined set of cortical and limbic target regions (H3). Fourth, motivated by recent evidence concerning acute psychedelic effects on subcortical–sensorimotor interactions (Girn et al., 2026), we examined connectivity between the caudate, putamen, and thalamus and somatomotor network B, one of the two sensorimotor networks of the Schaefer 17-network parcellation (H4).

To distinguish evidence for group differences from evidence supporting their absence, the analyses combined conventional hypothesis testing with effect-size estimation, Bayesian inference (Rouder et al., 2009), and equivalence testing (Lakens, 2017). Additional exploratory analyses investigated whole-brain network topology, connectivity between transmodal and unimodal systems, thalamic subdivisions, and associations between connectivity measures and individual differences in psychedelic experience and psychological insight (Davis et al., 2021). Together, these approaches were intended to characterise the extent to which functional connectivity patterns associated with the acute psychedelic state are also detectable in experienced users during ordinary resting-state conditions. More broadly, the study sought to clarify whether naturalistic psychedelic use is associated with widespread differences in intrinsic brain network organisation, with more selective differences involving particular functional systems, or with no detectable differences.

## II. RESULTS

We tested four preregistered hypotheses about whether users differ from non-users at rest, outside the acute state, in sets of connections that change during drug action (Introduction; Fig. 1). In H1 and H2, we examined the default mode network (DMN), within itself and with other networks, in H3 five regions involved in emotional processing, and in H4 the coupling of subcortical regions with sensorimotor cortex. Each outcome entered an ANCOVA with group, age, sex and mean framewise displacement, with false discovery rate (FDR) correction within each hypothesis. Because a non-significant test cannot show that groups are alike, every test was also complemented by a Bayes factor and an equivalence test (Methods). A Bayes factor for the null (BF_01_) above 3 means that the data are at least three times more likely under no difference than under a difference. The equivalence test (TOST) evaluates whether an effect is smaller than *d* = 0.5, the smallest effect of interest. Figure 2 and Table II show all twelve tests.

**FIGURE 1.**
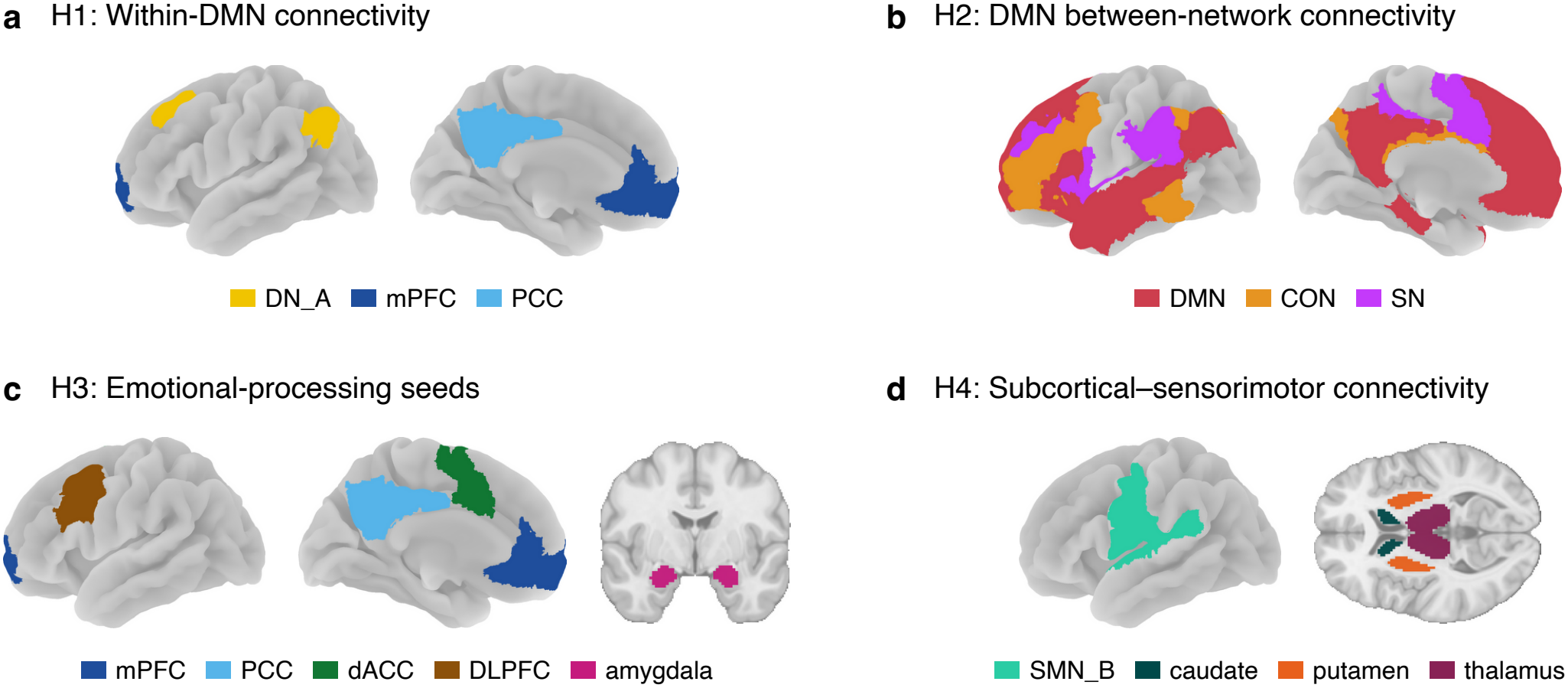
Networks and regions of the confirmatory hypotheses. (a) H1: default-mode subnetwork A (DN_A; Schaefer 200 parcellation, 17 networks) and the mPFC and PCC parcel sets of H1b. (b) H2: default mode (DMN), control (CON) and salience/ventral attention (SN) networks, labelled by the Schaefer 7-network atlas. (c) H3: the five seeds (cortical seeds, Schaefer parcel sets; bilateral amygdala, Harvard–Oxford atlas, coronal slice *y* = −4). Each seed’s connectivity is averaged over seven Harvard–Oxford target regions (anterior cingulate, frontal medial cortex, frontal pole, middle frontal gyrus, fusiform and parahippocampal gyri, amygdala; six for the amygdala seed), shown in Fig. 3b. Voxels shared by a seed and a target are assigned to the seed. (d) H4: somatomotor network B (SMN_B; lateral view, no medial parcels) and the bilateral caudate, putamen and thalamus seeds (Harvard–Oxford, 50% threshold; axial slice *z* = 6, anterior to the left). Networks use the Yeo/Schaefer colour convention; each seed has its own colour. Cortical regions are shown on the left pial surface of fsaverage; all analyses are bilateral.

**FIGURE 2.**
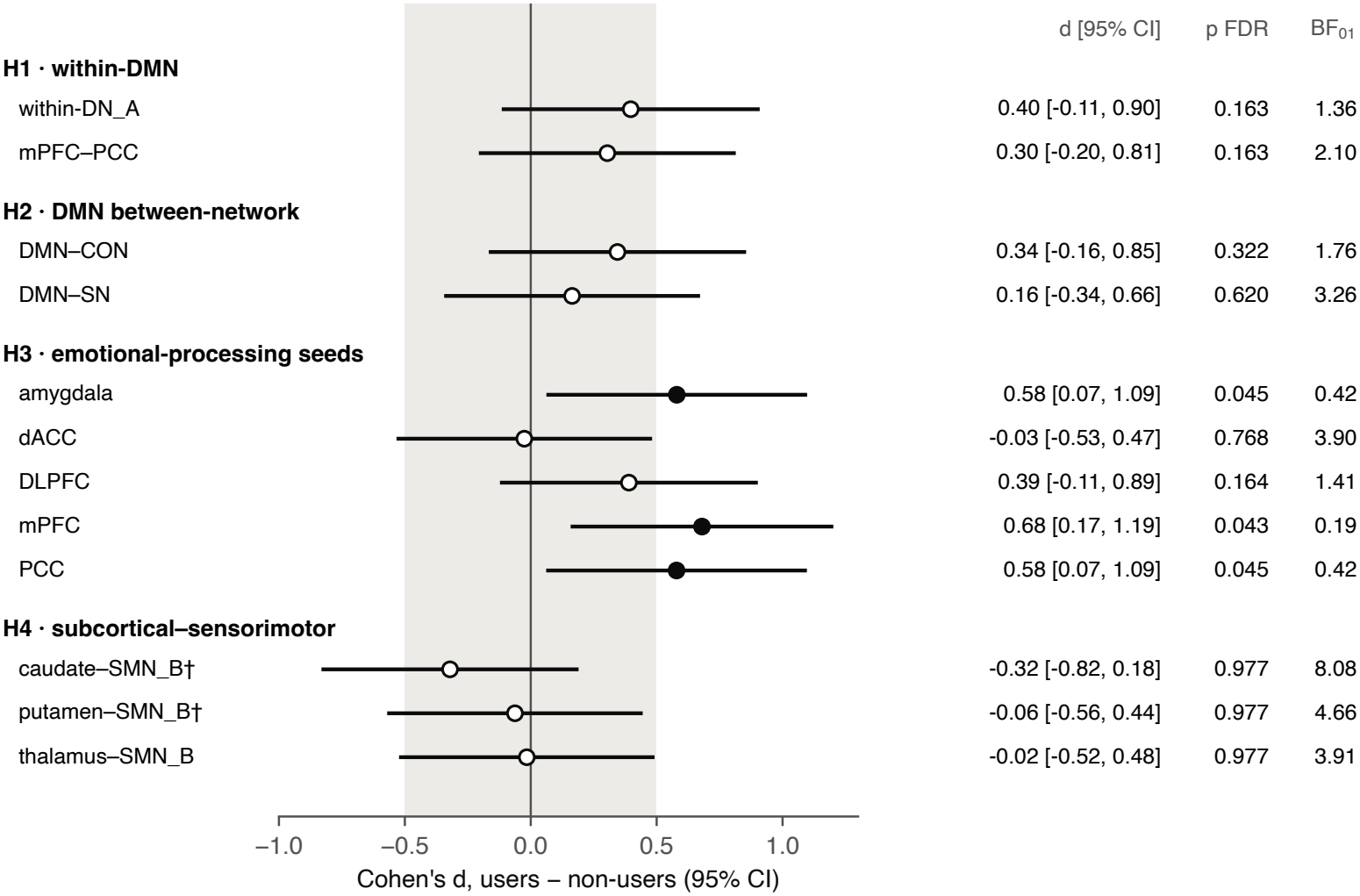
Group differences in all preregistered confirmatory tests (*N* = 64; 32 users, 32 non-users). Points: Cohen’s *d* (users − non-users) with 95% confidence intervals; filled points: FDR-corrected ANCOVA *p <* 0.05 within the hypothesis family (covariates age, sex, mean framewise displacement). Shaded: equivalence region (smallest effect size of interest, *d* = *±*0.5). BF_01_: Bayes factor for the null (JZS prior, *r* = 0.707); values above 3 indicate moderate evidence against a group difference. *†* one-tailed test (users *>* non-users), as preregistered; for these rows BF_01_ is one-sided, so values above 3 indicate moderate evidence against increased connectivity in users.

**TABLE 1.** Sample characteristics after the preregistered motion exclusions (*N* = 64). Mean (SD) or median (interquartile range). FD, framewise displacement; flagged volumes, volumes with FD *>* 0.3 mm and the following volume. *p*: Welch’s *t*-test (age, motion), *χ*^2^ test (sex) or Mann–Whitney *U* test (meditation, PERS-S, effective degrees of freedom). Psychedelic use is zero for non-users by design, and the Psychological Insight Questionnaire (PIQ; AMP, avoidance and maladaptive patterns; GAP, goals and adaptive patterns) was given to users only, so no test is shown. PERS-S, Perth Emotional Reactivity Scale, short form (Preece et al., 2019), positive and negative reactivity (maximum 45 each); added after the registration (Supplementary Table S19).

|  | Users | Non-users | *p* |
|---|---|---|---|
| *N* | 32 | 32 |  |
| Age, years | 28.8 (5.1) | 29.0 (7.5) | 0.892 |
| Sex, F / M | 18 / 14 | 18 / 14 | 1.000 |
| Mean FD, mm | 0.114 (0.045) | 0.109 (0.024) | 0.584 |
| Flagged volumes, *n* | 12.6 (24.9) | 9.7 (19.0) | 0.602 |
| Flagged volumes, % | 2.5 (5.0) | 1.9 (3.8) | 0.602 |
| Effective degrees of freedom | 79.2 (6.7) | 79.8 (9.2) | 0.888 |
| Psychedelic experiences |  |  |  |
| lifetime | 19.0 (14.8) | 0 |  |
| past year | 5.0 (6.5) | 0 |  |
| Meditation, lifetime hours | 25.0 (50.8) | 4.3 (28.0) | 0.122 |
| PIQ AMP | 4.22 (0.99) | — |  |
| PIQ GAP | 4.52 (0.85) | — |  |
| PERS-S positive | 36.0 (3.0) | 35.0 (8.0) | 0.167 |
| PERS-S negative | 24.5 (7.2) | 27.0 (8.8) | 0.148 |

**TABLE 2.** All preregistered confirmatory tests (*N* = 64; 32 users, 32 non-users). Group means are Fisher-*z* connectivity. *d*: Cohen’s *d* (users − non-users) with 95% CI; ANCOVA *p*: group effect with age, sex and mean FD as covariates; *p*_FDR_: Benjamini–Hochberg correction within the hypothesis family; perm. *p*: 10,000 permutations of the group labels; BF_01_: JZS Bayes factor for the null (*r* = 0.707; one-sided for H4a and H4b); TOST *p*: equivalence test against *d* = *±*0.5. H4a and H4b are one-tailed (users *>* non-users), as registered. Bold: *p*_FDR_ *<* 0.05.

| Test | Tail | Users | Non-users | *d* [95% CI] | ANCOVA *p* | *p*<sub>FDR</sub> | perm. *p* | BF<sub>01</sub> | TOST *p* |
|---|---|---|---|---|---|---|---|---|---|
| *H1: within-DMN connectivity* |  |  |  |  |  |  |  |  |  |
| H1a within-DN_A | two | 0.487 | 0.431 | 0.40 [−0.11, 0.90] | 0.084 | 0.163 | 0.084 | 1.36 | 0.341 |
| H1b mPFC–PCC | two | 0.826 | 0.750 | 0.30 [−0.20, 0.81] | 0.163 | 0.163 | 0.167 | 2.10 | 0.218 |
| *H2: DMN between-network connectivity* |  |  |  |  |  |  |  |  |  |
| H2a DMN–CON | two | 0.091 | 0.064 | 0.34 [−0.16, 0.85] | 0.161 | 0.322 | 0.160 | 1.76 | 0.268 |
| H2b DMN–SN | two | −0.058 | −0.073 | 0.16 [−0.34, 0.66] | 0.620 | 0.620 | 0.625 | 3.26 | 0.092 |
| *H3: seed-based connectivity of emotional-processing regions* |  |  |  |  |  |  |  |  |  |
| H3 amygdala | two | 0.184 | 0.131 | 0.58 [0.07, 1.09] | 0.027 | **0.045** | 0.027 | 0.42 | 0.625 |
| H3 dACC | two | 0.001 | 0.005 | −0.03 [−0.53, 0.47] | 0.768 | 0.768 | 0.767 | 3.90 | 0.031 |
| H3 DLPFC | two | 0.178 | 0.122 | 0.39 [−0.11, 0.89] | 0.131 | 0.164 | 0.134 | 1.41 | 0.330 |
| H3 mPFC | two | 0.330 | 0.241 | 0.68 [0.17, 1.19] | 0.009 | **0.043** | 0.008 | 0.19 | 0.763 |
| H3 PCC | two | 0.319 | 0.239 | 0.58 [0.07, 1.09] | 0.021 | **0.045** | 0.021 | 0.42 | 0.623 |
| *H4: subcortical–sensorimotor connectivity* |  |  |  |  |  |  |  |  |  |
| H4a caudate–SMN_B | one | −0.044 | 0.001 | −0.32 [−0.82, 0.18] | 0.904 | 0.977 | 0.906 | 8.08 | 0.238 |
| H4b putamen–SMN_B | one | 0.192 | 0.202 | −0.06 [−0.56, 0.44] | 0.581 | 0.977 | 0.593 | 4.66 | 0.043 |
| H4c thalamus–SMN_B | two | 0.094 | 0.097 | −0.02 [−0.52, 0.48] | 0.977 | 0.977 | 0.978 | 3.91 | 0.029 |

### A. Sample and head motion

We first examined whether the two groups were comparable and whether head motion could confound a group comparison of connectivity. Of the 67 participants with usable data (33 psychedelic users, 34 non-users; Methods), 64 were included in the analysis. The preregistered motion path excludes a participant when more than 30% of their volumes are flagged for framewise displacement (FD) above the threshold; at FD 0.3 mm, the threshold the quality-control path led to (see below), three participants crossed this rule (two non-users, one user), leaving 32 users and 32 non-users. Users and non-users did not differ in age (28.8 vs 29.0 years), sex (18 women and 14 men in each group), mean FD (0.114 vs 0.109 mm, Welch *p* = 0.58) or the share of flagged volumes (2.5% vs 1.9%, *p* = 0.60; Table I). Users reported a median of 19 lifetime psychedelic experiences (interquartile range 14.8) and 5 in the past year; the groups did not differ in lifetime meditation practice (median 25 vs 4.3 hours, *p* = 0.12), nor in the other variables on which the original study had matched them: education, place of residence, alcohol and cannabis use and lifetime use of other substances (all *p* ≥ 0.11; Supplementary Table S3).

Motion during scanning can substantially distort estimates of functional connectivity and, with them, group comparisons (Parkes et al., 2018; Power et al., 2012). Head motion was related to connectivity in the full sample. At the registered first-pass threshold of FD 0.5 mm (*N* = 67), participants’ mean connectivity correlated with their mean FD (Spearman *ρ* = 0.39, *p* = 0.001), the registered trigger for a tighter threshold. At FD 0.3 mm the correlation weakened but remained (*ρ* = 0.33, *p* = 0.009, *N* = 64), the share of edges whose connectivity correlated with motion (QC–FC) fell from 14.1% to 9.6%, and this edge-wise relation depended only weakly on the distance between nodes (*r* = −0.035). Tightening stopped at 0.3 mm, a deviation from the registered rule described in Methods. At FD 0.2 mm the correlation did not change (*ρ* = 0.32), while ten participants exceeded the 30% rule (Supplementary Table S4). Mean FD is a covariate in every model below.

### B. Connectivity within the default mode network

In H1, we compared connectivity within subnetwork A of the DMN (DN_A) and between its medial prefrontal (mPFC) and posterior cingulate (PCC) parcels. Acute psychedelics weaken connectivity within networks (Berkovitch et al., 2025; Girn et al., 2026), but for users tested at rest the registration made no directional prediction. Neither test passed FDR correction. Connectivity within DN_A and between the mPFC and PCC was higher in users (*d* = 0.40 and 0.30). The Bayes factors favoured neither a difference nor its absence (BF_01_ = 1.36 and 2.10), and neither effect was small enough to count as equivalent to zero.

### C. Coupling of the default mode network with control and salience networks

In H2, we compared the connectivity of the DMN with the control (CON) and salience/ventral attention (SN) networks. During drug action, the connectivity of the DMN with other networks changes (Berkovitch et al., 2025; Roseman et al., 2014; Tagliazucchi et al., 2016), and here too the registration made no directional prediction. Neither test passed correction. DMN–CON connectivity was higher in users (*d* = 0.34), with a Bayes factor that favoured neither hypothesis (BF_01_ = 1.76) and no equivalence. DMN–SN connectivity differed little (*d* = 0.16). Its Bayes factor gave moderate evidence for no difference (BF_01_ = 3.26), but the estimate was not precise enough to show equivalence within *d* = *±*0.5. The same held when parcels were assigned to the networks through their 17-network labels, the registered alternative (Supplementary Table S6).

### D. Connectivity of emotional-processing regions

Psychedelic experiences are often accompanied by strong emotions (Griffiths et al., 2006; Kraehenmann et al., 2015; Moujaes et al., 2025; Mueller et al., 2017), and changes in emotional functioning are among the effects reported to last beyond the drug state (Aday et al., 2020; Barrett et al., 2020). In H3, we therefore asked whether five regions involved in emotional processing differ in their connectivity with predefined cortical and limbic targets in users and non-users, without a directional prediction. The seeds were the bilateral amygdala, the dorsal anterior cingulate cortex (dACC), the dorsolateral prefrontal cortex (DLPFC), the mPFC and the PCC. For each seed, the outcome was its mean correlation with seven target regions of the Harvard–Oxford atlas implicated in emotional processing (six for the amygdala seed, which was not correlated with itself). Higher values indicate more strongly correlated activity between a seed and its targets.

Three of the five seeds, the amygdala, mPFC and PCC, showed stronger connectivity with their targets in users compared to non-users (Fig. 3a). The effects were moderate in size (*d* = 0.58–0.68) and passed correction (*p*_FDR_ ≤ 0.045). Permutation tests gave the same result, and so did the registered variant in which voxels shared by a seed and a target count for both (Supplementary Table S6). The Bayes factor for a difference (BF_10_, the inverse of BF_01_) gave moderate evidence for the mPFC effect (BF_10_ = 5.3, from 4.8 to 5.5 across prior widths). For the amygdala and the PCC, it was inconclusive despite the significant tests (BF_10_ = 2.4 in both cases). The dACC seed did not differ between groups and was equivalent within *d* = *±*0.5 (TOST *p* = 0.031). The DLPFC seed did not pass correction, and its Bayes factor favoured neither hypothesis (*d* = 0.39, BF_01_ = 1.41).

**FIGURE 3.**
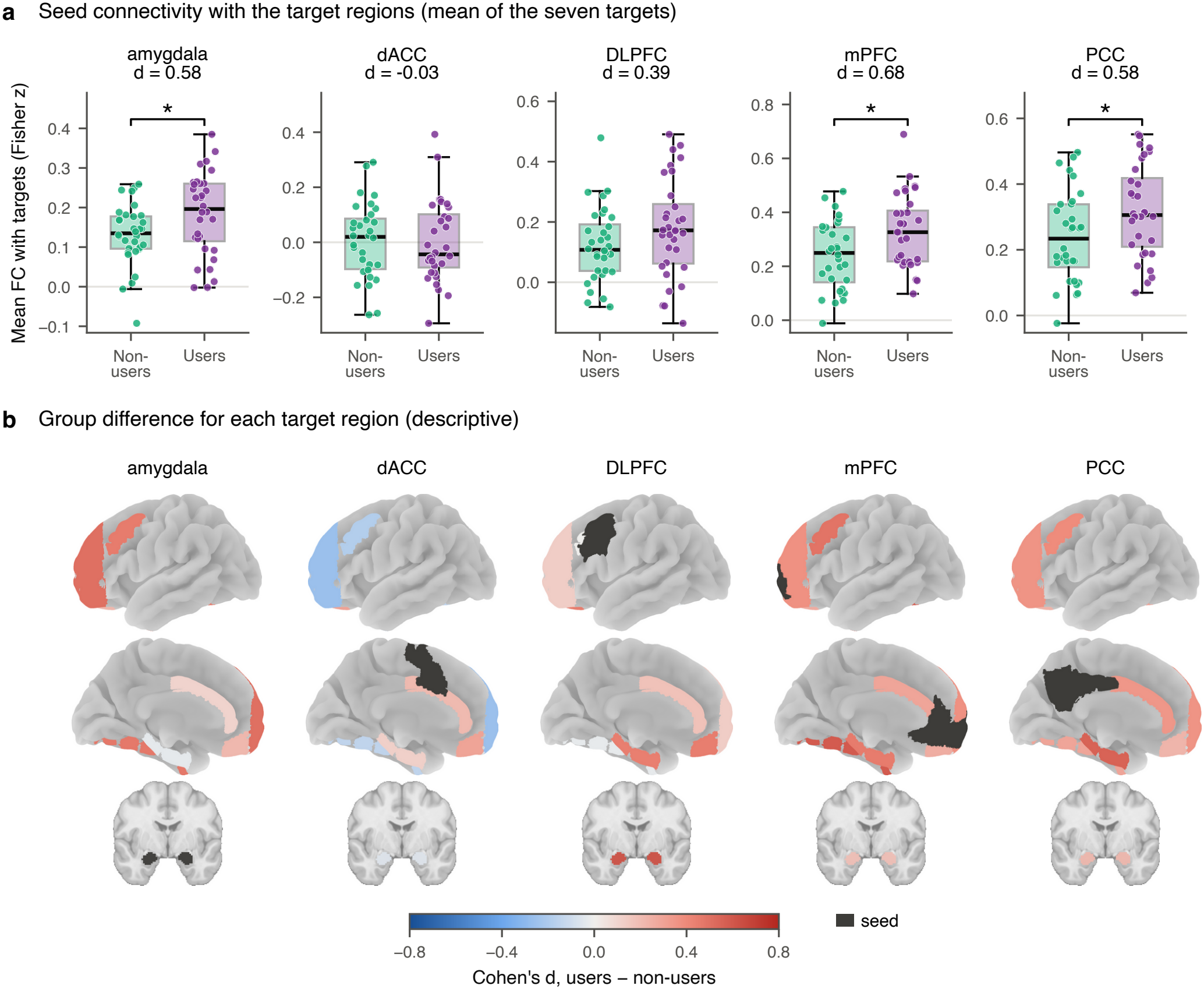
Seed-based connectivity of emotional-processing regions (H3; *N* = 64). (a) The H3 outcome for each seed: mean Fisher-*z* connectivity between the seed and its seven Harvard–Oxford target regions (six for the amygdala seed, which is not correlated with itself). Box plots (interquartile range, median, whiskers to 1.5 *×* IQR) with participants as points; Cohen’s *d* (users − non-users) above each panel; ∗ FDR-corrected ANCOVA *p <* 0.05 (age, sex, mean framewise displacement). (b) Unadjusted Cohen’s *d* for each seed–target pair, descriptive (no test per target): the outcome in (a) is the mean over these targets. Under each seed, its Harvard–Oxford targets are coloured by *d* on the lateral and medial left pial surface (fsaverage) and, for the amygdala target, on a coronal slice (*y* = −4); the seed is shown in dark grey. Voxels shared by a seed and a target are assigned to the seed. Cortical regions are shown on the left hemisphere; all analyses are bilateral. The values as a table: Supplementary Table S7.

Was the difference concentrated in one target or shared across them? Figure 3b shows the group difference for each seed–target pair, as an unadjusted effect size without a test per pair. For the amygdala, mPFC and PCC seeds, it was positive in 19 of their 20 seed–target pairs. The exception was amygdala–parahippocampal gyrus (*d* = −0.04). Among these three seeds, it was largest for mPFC–fusiform gyrus (*d* = 0.58), PCC–parahippocampal gyrus (0.55) and amygdala–frontal pole (0.50). No voxel survived family-wise error correction in the whole-brain seed-to-voxel maps, which the registration included as a descriptive analysis (Supplementary Fig. S6). The mPFC and PCC outcomes were strongly correlated across participants (*r* = 0.89), so their two effects largely reflect one difference.

### E. Subcortical–sensorimotor connectivity

In H4, we compared the connectivity of the caudate, putamen and thalamus with somatomotor network B (SMN_B). H4 was the only network hypothesis with a registered direction. During drug action, the caudate and putamen become more strongly coupled with somatomotor networks (Girn et al., 2026), and we expected the same increase in users. Users showed no such increase. Caudate–SMN_B connectivity was lower in users (*d* = −0.32), and putamen–SMN_B connectivity hardly differed (*d* = −0.06). For both, the Bayes factor of the one-tailed test gave moderate evidence against the predicted increase (BF_01_ = 8.08 and 4.66). Putamen–SMN_B connectivity was also equivalent between groups (TOST *p* = 0.043), and two-tailed tests of the caudate and putamen did not pass correction either (Supplementary Table S6). For the thalamus, the registration expected no difference. In the mega-analysis (Girn et al., 2026), its acute effect appeared mainly after global signal regression, which our pipeline does not apply (Methods). Thalamus–SMN_B connectivity indeed did not differ (*d* = −0.02) and was equivalent between groups (TOST *p* = 0.029). In sum, none of the network hypotheses (H1, H2 and H4) separated the groups, and for subcortical–sensorimotor connectivity the data favoured the absence of the increase seen during drug action.

### F. Sensitivity and robustness

These results could depend on the motion threshold, on who was excluded and on the parcellation. The registered checks added lifetime meditation hours as a covariate, repeated H3 and H4 with the Schaefer 400 and Power 264 parcellations instead of Schaefer 200, and looked for influential observations. We added variants with other motion thresholds and exclusions, including one without the two users whose runs lacked distortion correction, one with the atlases in the template space of the data and one with regressors for the initial non-steady-state volumes (Methods). Supplementary Tables S9 to S11 and Fig. S7 report every test in every variant. The conclusions for H1, H2 and H4 were the same in all of them. Two equivalence results were less stable. With the atlases in the template space of the data, the dACC and thalamus outcomes were no longer equivalent between groups (TOST *p* = 0.061 and 0.053), while their Bayes factors still favoured no difference (BF_01_ = 3.62 and 3.70). No participant was an influential observation under the registered criterion (largest internally studentised residual 3.25, below 3.5), so no model was rerun.

Across the variants, the amygdala, mPFC and PCC effects kept their direction and a moderate size (*d* = 0.46– 0.76), but whether they passed correction depended on the variant. All three passed in five variants (*p*_FDR_ ≤ 0.045): with meditation hours as a covariate, with all 67 participants at the first-pass threshold of FD 0.5 mm, with the Schaefer 400 parcellation, with the atlases in the template space of the data, and with regressors for the initial non-steady-state volumes. With Schaefer 400, the mPFC effect was the largest of all variants (*d* = 0.76, BF_10_ = 11). In the two variants that also excluded the five participants flagged by visual review of motion (mean FD ≥ 0.2 mm or a single-volume FD ≥ 5 mm; not registered; *N* = 62), none of the three passed correction (*p*_FDR_ = 0.054–0.058). The Power 264 atlas, whose cortical seeds are small 5-mm spheres, kept the direction (*d* = 0.46–0.58), but no effect passed correction (*p*_FDR_ = 0.112). Without the two users whose runs lacked distortion correction (*N* = 62), the effect sizes stayed close to those of the primary analysis (*d* = 0.55–0.68, against 0.58–0.68). In this variant, the mPFC effect alone passed correction (*p*_FDR_ = 0.046). The regressors for the initial non-steady-state volumes changed no effect size by more than 0.02, and every test reached the same conclusion as in the primary analysis.

### G. Exploratory analyses

The exploratory analyses extended the comparison beyond the registered hypotheses and carry no confirmatory inference (Methods). We first compared graph measures of the whole-brain network (E1) and the participation coefficient of the DMN (E2; Supplementary Table S15). A region’s participation coefficient is high when its connections are spread evenly across networks. Modularity was slightly higher in users (*d* = 0.23, BF_01_ = 2.71), the opposite direction to the decrease in modularity under LSD (Tagliazucchi et al., 2016). Global efficiency, mean strength and the mean participation coefficient gave moderate evidence for no difference (BF_01_ = 3.2–3.8). For the DMN, participation was inconclusive (*d* = 0.31, BF_01_ = 2.07).

During drug action, connectivity between transmodal and unimodal networks increases (Girn et al., 2026). In users at rest, this pattern was absent (E5; Supplementary Table S20). The mean over three a priori network pairs (Methods) differed little (*d* = 0.11), with moderate evidence for no difference (BF_01_ = 3.58). A broad transmodal *×* unimodal set including the dorsal attention network was also equivalent between groups (TOST *p* = 0.046). Because H4c averaged over the whole thalamus, it could miss a difference confined to some of its nuclei. Splitting the thalamus into ventral and dorsal nuclei (E6; Supplementary Table S21) showed no such difference. With the registered thalamic atlas, *d* was −0.18 for the ventral and 0.03 for the dorsal nuclei, and the parcellation of the mega-analysis (Girn et al., 2026) gave −0.10 and 0.01. All four Bayes factors gave moderate evidence for no difference.

We also asked whether connectivity scales with the amount of psychedelic experience, as it might if repeated use changed it. Within users (E3; *N* = 32), we correlated the six registered connectivity indices with four measures: lifetime psychedelic experiences, the two scales of the Psychological Insight Questionnaire and meditation hours. None of the 24 Spearman correlations passed FDR correction (smallest *p*_FDR_ = 0.598), and neither did the partial correlations controlling for age, sex and mean FD. The largest was a negative correlation between thalamus–SMN_B connectivity and the goals-and-adaptive-patterns scale (*ρ* = −0.40, uncorrected *p* = 0.025). Across both groups (E4; *N* = 64), correlations with lifetime psychedelic experiences and meditation hours were small (all | *ρ*| ≤ 0.20), and none passed correction. The registered stratification of users by primary substance could not be run, because the primary substance was not recorded (Methods). In sum, no exploratory measure separated the groups, and connectivity did not scale with psychedelic experience.

## III. DISCUSSION

In this preregistered study, we compared resting-state functional connectivity between experienced naturalistic users of classic psychedelics and non-users. Users had been instructed to abstain for at least 30 days, so they were scanned well outside the acute and sub-acute phases. Compared with non-users, users showed stronger coupling of the amygdala, medial prefrontal cortex (mPFC) and posterior cingulate cortex (PCC) with regions involved in emotional processing, a moderate effect (Cohen’s *d* = 0.58 to 0.68) that passed correction for multiple comparisons. None of the network-level changes that characterise the acute psychedelic state was found, although the evidence was inconclusive for connectivity within the default mode network (DMN) and between the DMN and the control network. The data gave moderate evidence against an increase in users in subcortical–sensorimotor coupling and in connectivity between transmodal and unimodal networks. Long-term naturalistic users have rarely been studied with neuroimaging (Wójcik et al., 2026). Our resting-state fMRI results complement task-based fMRI in the same participants (Orłowski et al., 2026) and resting-state electroencephalography (EEG) in a larger sample of users (Wójcik et al., 2026).

During drug action, psychedelics change connectivity in a pattern that recurs across drugs and research sites. In a mega-analysis of 11 datasets and five drugs, Girn et al. (2026) found increased connectivity between transmodal networks (default, frontoparietal and limbic) and unimodal networks (visual and somatomotor). The caudate and putamen became more strongly coupled with sensorimotor networks, and connectivity within networks showed weak-to-moderate reductions. In the present sample, this transmodal–unimodal pattern was absent. The caudate and putamen did not show the increased coupling with somatomotor network B. Within the DMN, the direction was the opposite of the acute reductions, but the evidence was inconclusive.

With 64 participants, the smallest effect we could detect with 80% power was *d* = 0.72, so smaller effects, such as those within the DMN, cannot be excluded. The absence of network-level differences agrees with resting-state EEG in naturalistic users, which showed mostly null differences from non-users (Wójcik et al., 2026). Longitudinal studies after a single dose suggest that most, but not all, connectivity changes resolve within weeks. In ten healthy volunteers, connectivity within the executive control network was decreased one week after a single dose of psilocybin, and no change was found at three months (McCulloch et al., 2022b). Siegel et al. (2024) found that whole-brain connectivity had mostly returned to baseline within three weeks after psilocybin, with a persistent decrease in connectivity between the anterior hippocampus and the DMN. In a small open-label pilot, the number of significant resting-state connections was still increased one month after psilocybin (Barrett et al., 2020).

The longitudinal studies above tracked within-person changes after controlled psilocybin administration. Our users had instead taken psychedelics repeatedly in naturalistic settings (at least ten lifetime experiences; median 19). In naturalistic use, the substance taken, motives, expectations and social circumstances can vary from one occasion to the next, whereas research protocols standardise much of the dosing context. The importance of this context has been emphasised in psychedelic research (Carhart-Harris et al., 2018). Motives and intentions have been associated with acute subjective responses (Adamczyk et al., 2026; Haijen et al., 2018), and features of the acute experience with well-being at follow-up (Haijen et al., 2018; Kettner et al., 2021). Such variability could make the lasting effects of use differ between users and so weaken group-level network differences, or it could relate only to specific connectivity patterns. Our data cannot separate these possibilities.

In H3, three of five emotional-processing seeds, the amygdala, mPFC and PCC, were more strongly coupled with their targets in users. The difference was moderate, spread over several targets and stable in direction across nine variants of the analysis, but whether it passed correction depended on which participants were excluded and on the parcellation (Results). We therefore read it as a moderate and diffuse difference that needs replication in an independent sample. In the same participants, Orłowski et al. (2026) found weaker responses to angry faces in limbic and salience regions during an emotion recognition task. In two default mode regions, the frontal medial cortex and the parahippocampal gyrus, responses also differed less between emotional expressions. These two regions are among our targets, so stronger resting coupling with them may relate to how users process emotional faces, although our data cannot test this link.

How psychedelics affect emotional processing beyond the acute state remains unclear. Acute effects on emotion may not carry over into the long term, and lasting changes, if they occur, may involve neural plasticity in circuits linking the amygdala, hippocampus and prefrontal cortex, although such circuit-level changes have yet to be shown in humans (Moujaes et al., 2025). Stronger resting coupling of the amygdala with lateral and anterior prefrontal targets in users could reflect such changes. If so, coupling might scale with the amount of psychedelic experience. Within users, however, the coupling of the amygdala, mPFC and PCC seeds was not significantly correlated with the number of psychedelic experiences (Spearman *ρ* = 0.09 to 0.26). It was also not related to self-reported emotional reactivity on the Perth Emotional Reactivity Scale (largest *ρ* = 0.31, *p* = 0.09; Supplementary Tables S18 and S19). With 32 users, these analyses could detect only large associations. Moreover, the Perth scale indexes emotional reactivity in general, whereas resting coupling of these regions may relate to specific emotions. Measures that distinguish such emotions, as recommended for psychedelic research (Moujaes et al., 2025), could test this link in future studies.

A difference between users and non-users may follow from repeated psychedelic experiences, or it may predate them. People who choose to take psychedelics may differ from others in personality or life history, and such traits could also shape connectivity. Two features of the design reduce this concern but cannot remove it. Non-users had never taken a psychedelic but declared that they would be willing to, so both groups were open to psychedelic use. The groups were also matched on age, sex, education, other substance use and meditation practice. The lack of a correlation with the number of experiences fits a difference that predates use. It is also compatible with an effect that appears after a few experiences and does not grow further. Separating these possibilities requires longitudinal designs that scan people before and after their first psychedelic experiences.

The data come from a single site, and the sample size limits power, as noted above. The survey of Orłowski et al. (2026) asked about classic psychedelics as one category, so we could not compare substances. As registered, we did not remove the global signal, the mean signal over the whole brain, because psychedelic exposure may change it. Acute findings differ in part between analyses with and without this step (Girn et al., 2026). At the final motion threshold of 0.3 mm framewise displacement, mean connectivity remained weakly correlated with head motion (*ρ* = 0.33). Head motion did not differ between groups and entered every model as a covariate.

Taken together, experienced naturalistic users differed from non-users in the resting coupling of emotion-related regions, but not in the network changes that mark the acute psychedelic state. If repeated psychedelic use changes resting-state connectivity in a lasting way, our data suggest that the change does not reproduce the network changes seen during drug action and may instead involve regions related to emotional processing.

## IV. METHODS

### A. Preregistration

The study is a preregistered secondary analysis of the resting-state data of Orłowski et al. (2026). Their original registration (OSF CQUJR; Orłowski et al., 2024) contained a brief plan for resting-state connectivity. The present analysis plan is an amendment that operationalised those hypotheses and added H4 after the mega-analysis of Girn et al. (2026). It was registered separately on 24 June 2026 (OSF 28mjc, https://osf.io/28mjc), before any connectivity metric had been computed. The registered form of this amendment is the preregistration, and it is mirrored verbatim in the analysis repository. Every point at which the analysis departs from or goes beyond its text is listed in Supplementary Table S1, with the deviations in Table III. The parcel-level definitions of the seeds and the list of target regions are in the analysis plan committed to the analysis repository on the day of registration (Supplementary Table S1).

**TABLE 3.**
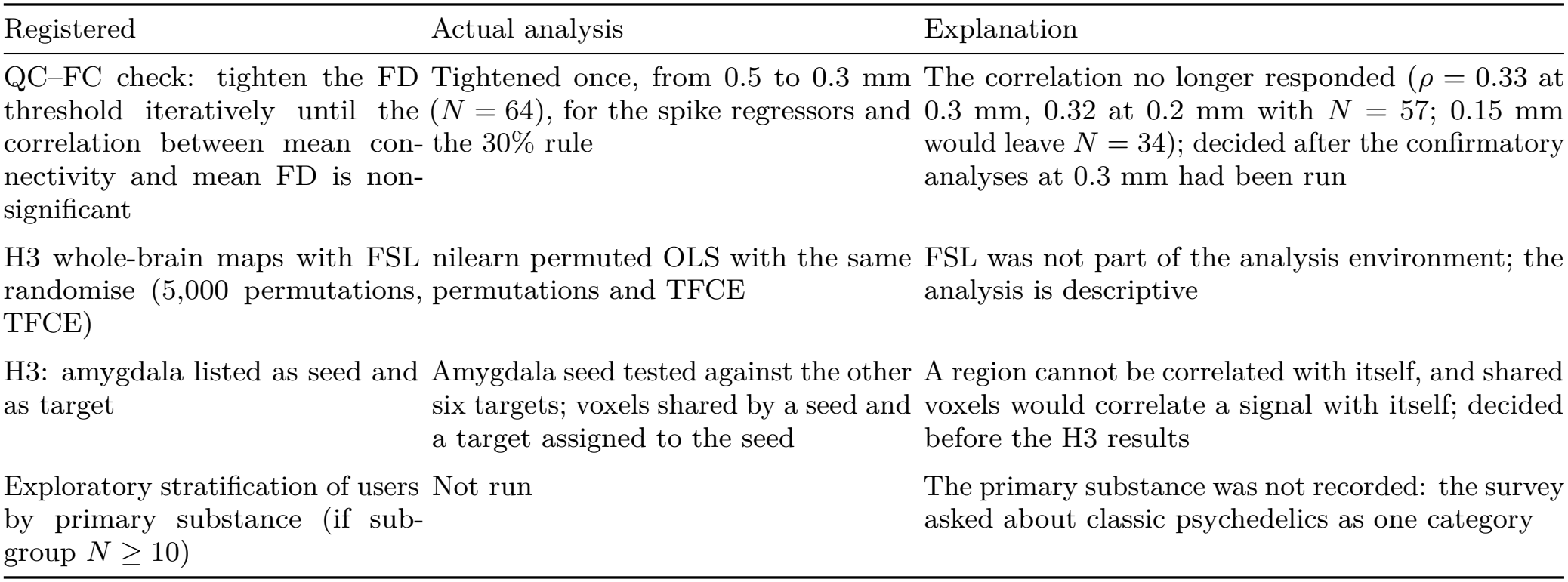
Deviations from the registered analysis plan (OSF 28mjc).

| Registered | Actual analysis | Explanation |
|---|---|---|
| QC–FC check: tighten the FD threshold iteratively until the correlation between mean con-nectivity and mean FD is non-significant | Tightened once, from 0.5 to 0.3 mm (*N* = 64), for the spike regressors and the 30% rule | The correlation no longer responded (*ρ* = 0.33 at 0.3 mm, 0.32 at 0.2 mm with *N* = 57; 0.15 mm would leave *N* = 34); decided after the confirmatory analyses at 0.3 mm had been run |
| H3 whole-brain maps with FSL randomise (5,000 permutations, TFCE) | nilearn permuted OLS with the same permutations and TFCE | FSL was not part of the analysis environment; the analysis is descriptive |
| H3: amygdala listed as seed and as target | Amygdala seed tested against the other six targets; voxels shared by a seed and a target assigned to the seed | A region cannot be correlated with itself, and shared voxels would correlate a signal with itself; decided before the H3 results |
| Exploratory stratification of users by primary substance (if sub-group *N* ≥ 10) | Not run | The primary substance was not recorded: the survey asked about classic psychedelics as one category |

At registration, fMRIPrep had been run on the full dataset, so framewise-displacement traces and carpet plots had already been inspected. No connectivity matrix, seed map or group comparison had been computed. Group membership was known to the analysts, and no blinding was applied. Instead, the hypotheses, parcellation, seed definitions, covariates, correction scheme, statistical test, Bayesian and equivalence reporting and motion-handling rules were fixed in the registered text. Where that text left an implementation choice open (for example, which Schaefer parcels form a seed), the choice was made and recorded in the repository before the corresponding group result was computed (Section IV D).

### B. Participants

Participants were the 67 adults of the Orłowski et al. (2026) fMRI study, scanned in Kraków, Poland. They were recruited through an online survey (2,573 respondents) distributed by the Centre for Brain Research of the Jagiellonian University and Polish harm-reduction organisations. Psychedelic users had taken classic psychedelics (LSD, psilocybin mushrooms, DMT, changa, mescaline or ayahuasca) on at least ten occasions, excluding microdosing. They had been instructed to abstain from them for at least 30 days before scanning. Non-users had no history of psychedelic use but expressed a willingness to use them in the future. Exclusion criteria were a current or past psychiatric or neurological diagnosis, a history of substance dependence, current psychoactive medication, MRI contraindications and left-handedness. The groups were matched on age, sex, education, settlement size, alcohol use (Alcohol Use Disorders Identification Test–Consumption, AUDIT-C), cannabis use (Cannabis Use Disorders Identification Test–Revised, CUDIT-R), lifetime and past-year use of other psychoactive substances, and lifetime meditation practice. Of 69 participants scanned (34 users, 35 non-users), the original team excluded two, one from each group: one discontinued the session, and one disclosed non-compliance with the inclusion criteria. This left 33 users and 34 non-users. The study was conducted in accordance with the Declaration of Helsinki and approved by the Human Ethics Committee of SWPS University of Social Sciences and Humanities, Warsaw (13/2020). Participants gave written informed consent and received financial compensation.

Behavioural variables for the exploratory analyses came from the questionnaire table of Orłowski et al. (2026) (OSF 46gmu). These were the lifetime number of psychedelic experiences, with the past-year number reported descriptively, and lifetime meditation in hours, computed from the duration, frequency and session length of practice. For users, they also included the two subscales of the Psychological Insight Questionnaire (PIQ; Davis et al., 2021), avoidance and maladaptive patterns (AMP) and goals and adaptive patterns (GAP). The survey recorded classic psychedelics as one category, so the primary substance of each user is not known and the registered stratification by substance could not be run (Table III).

### C. MRI acquisition and preprocessing

Data were acquired on a 3T Siemens Magnetom Prisma with a 64-channel head coil at the Centre for Brain Research, Jagiellonian University (Orłowski et al., 2026). A T1-weighted MPRAGE was acquired first (0.9 mm isotropic, 192 sagittal slices, field of view 240 mm, TR 2300 ms, TE 2.32 ms, TI 900 ms, flip angle 8°, GRAPPA 2). It was followed by a 10-minute resting-state run (500 volumes) and then by the emotional face task analysed by Orłowski et al. (2026). Functional images used the CMRR multiband echo-planar sequence (Moeller et al., 2010) with 42 axial slices, 3 mm isotropic voxels, a field of view of 192 mm and a 64 *×* 64 matrix (TR 1200 ms, TE 27 ms, flip angle 75°, multiband factor 2, GRAPPA 2). Phase encoding was anterior to posterior, with a reverse-phase-encoded acquisition for distortion correction. During the resting-state run, participants had their eyes closed, as in several studies of the acute psychedelic state (Carhart-Harris et al., 2012; Preller et al., 2018; Roseman et al., 2014; Tagliazucchi et al., 2016).

Preprocessing used fMRIPrep 24.0.1 (Esteban et al., 2019), with ANTs 2.5, FreeSurfer 7.3.2 and FSL 6.0.7 in its container. The anatomical image underwent intensity correction, skull stripping, tissue segmentation and non-linear normalisation. The functional images underwent slice-timing and head-motion correction, susceptibility distortion correction from the reverse-phase-encoded images, boundary-based coregistration and a single resampling into MNI152NLin2009cAsym space at the native 3 mm resolution. For two users, no fieldmap was available for the resting-state run, so their runs were not corrected for susceptibility distortion. Denoising was done in nilearn (Abraham et al., 2014) as one regression per participant. Its regressors were 24 head-motion parameters (six rigid-body parameters, their temporal derivatives and the squares of both) and the first five anatomical CompCor components of white matter and the first five of cerebrospinal fluid (Behzadi et al., 2007), computed by fMRIPrep within its white-matter and cerebrospinal-fluid masks. They also included the cosine drift regressors of fMRIPrep (128 s cutoff, the high-pass side of the registered 0.008–0.1 Hz band) and one spike regressor for every flagged volume (Power et al., 2014). The low-pass filter at 0.1 Hz (Butterworth) was applied in the same step, and the data were linearly detrended. Volumes were flagged when framewise displacement (FD), as computed by fMRIPrep (Power et al., 2012), exceeded the threshold, together with the following volume. The registered threshold was 0.5 mm, and the primary analysis uses 0.3 mm, the threshold to which the registered motion check led (below). No global signal regression was applied, as registered. Psychedelic exposure may alter the global signal through 5-HT_2A_ receptors, so removing it could remove part of a group difference. No spatial smoothing was applied before the parcel and seed analyses, and the seed-to-voxel maps were smoothed at 6 mm FWHM at the group stage.

Three registered motion checks preceded the hypothesis tests, after the exclusion of participants with more than 30% of volumes flagged. The first correlated each participant’s mean connectivity (the mean of the Fisher-*z* matrix) with their mean FD across participants (Spearman), and a significant correlation tightened the FD threshold. The second compared mean FD between groups (Welch’s *t*-test). Had the groups differed, the highest-motion participants of the higher-motion group would have been excluded iteratively. The third reported the edge-wise QC–FC diagnostic (Ciric et al., 2017; Parkes et al., 2018). It gave the share of edges whose connectivity correlated with mean FD across participants (Spearman, *p <* 0.05 uncorrected) and the Pearson correlation of these edge-wise correlations with the Euclidean distance between parcel centroids. The number of flagged volumes per group is reported as the loss of temporal degrees of freedom. We also estimated each participant’s effective temporal degrees of freedom, a descriptive measure that was not registered. White-noise series were cleaned with the participant’s confound regressors and low-pass filter, as the BOLD data were, and the variance of their Fisher-*z* correlations gave the degrees of freedom (1*/*var(*z*) + 3; Table I). The first check was significant at FD 0.5 mm and remained so at 0.3 mm, whereas the registered rule tightens the threshold until the correlation is non-significant. Tightening stopped at 0.3 mm because the correlation no longer responded (*ρ* = 0.33 at 0.3 mm, 0.32 at 0.2 mm, where ten participants exceeded the 30% rule), while each step removed participants. At 0.15 mm, only 34 participants would have remained. The decision to stop at 0.3 mm was made after the confirmatory analyses at that threshold had been run (Table III). Mean FD is a covariate in every model.

### D. Functional connectivity

Cortical parcels were the 200 parcels of the Schaefer atlas in its 17-network version (Schaefer et al., 2018; Yeo et al., 2011). The atlas was used in the version nilearn provides by default, at 2 mm in the FSL MNI152NLin6Asym space, as was the Harvard–Oxford atlas below. Both were resampled to the BOLD grid by nearest-neighbour interpolation on the image affines, without a template-to-template warp. Because the BOLD data are in MNI152NLin2009cAsym, all confirmatory tests were repeated with the same atlases in that space, distributed by TemplateFlow (Ciric et al., 2022), to check that the choice of template did not affect the results. The regions overlapped closely between the two spaces, with 83–97% of their voxels shared, and the conclusions did not change (Supplementary Tables S9 and S12). The mean time series of each parcel was correlated with every other (Pearson) and Fisher-*z* transformed, giving one 200 *×* 200 matrix per participant. H1a was the mean over all distinct parcel pairs of the default-mode subnetwork A (DN_A; the DefaultA parcels). H1b was the Fisher-*z* correlation between the mPFC signal, the mean time series of the six DefaultA_PFCm parcels, and the PCC signal, the mean of the four DefaultA_pCunPCC parcels. For H2, each parcel took the label it carries in the Schaefer 7-network atlas, giving 46 default mode (DMN), 30 control (CON) and 22 salience/ventral attention (SN) parcels. H2a and H2b were the mean Fisher *z* over all DMN–CON and DMN–SN parcel pairs. The analysis plan can also be read as collapsing the 17-network names into their 7-network families, which assigns 31 parcels to a different network than the 7-network atlas does. This labelling was run as a sensitivity analysis with its own FDR family.

The H3 seeds were the bilateral amygdala, dorsal anterior cingulate cortex (dACC), dorsolateral prefrontal cortex (DLPFC), mPFC and PCC. The amygdala came from the Harvard–Oxford subcortical atlas (Desikan et al., 2006; Frazier et al., 2005; Makris et al., 2006) at 50% probability, left and right merged. The cortical seeds were sets of Schaefer parcels of the network named in the plan, restricted to the named region. The dACC seed comprised the four SalVentAttnA_FrMed parcels, and the DLPFC seed the nine ContA_PFCl, ContB_PFCl and ContB_PFCld parcels. The mPFC and PCC seeds were those of H1b. Target regions were the seven regions of interest of Orłowski et al. (2026), from the Harvard–Oxford cortical atlas at 50%. They were the anterior cingulate gyrus, frontal medial cortex, frontal pole, middle frontal gyrus, fusiform cortex (the four fusiform labels combined), parahippocampal gyrus (anterior and posterior divisions) and the amygdala. Every region’s signal was the mean over its voxels on the 3 mm BOLD grid. Seeds and targets overlap, because the mPFC, PCC, dACC and DLPFC parcels lie partly inside the anterior cingulate, frontal medial cortex, frontal pole and middle frontal gyrus labels. Voxels shared by a seed and a target were therefore assigned to the seed, which keeps each seed identical across hypotheses. The overlap-included version was run as a sensitivity analysis. The amygdala seed, listed in the registration as seed and target, was correlated with the six remaining targets. The H3 outcome for a seed was the mean Fisher *z* over its targets.

The H4 seeds were the bilateral caudate, putamen and thalamus from the same subcortical atlas. Their mean signals were correlated with the time series of each of the 15 somatomotor-B (SomMotB; SMN_B) parcels, and the outcome was the mean Fisher *z* over these parcels. For the registered parcellation robustness check, H3 and H4 were recomputed with two other cortical parcellations. The first was the Schaefer 400-parcel atlas, with the cortical seeds and networks defined by the same label rules: mPFC 12, PCC 12 and dACC 7 parcels, and SMN_B 31 parcels. Because this atlas has no ContB_PFCl parcels, its DLPFC seed is the 12 ContA_PFCl and ContB_PFCld parcels. The second was the 264 regions of Power et al. (2011) as 5 mm spheres. Each sphere was assigned to the Schaefer parcel containing its centre, and a cortical seed comprised the spheres inside its parcels. The subcortical seeds are atlas-defined and identical across versions. The registration added whole-brain maps to H3 as a descriptive supplement, not used for confirmatory inference. For these maps, each H3 seed signal was correlated with every voxel of the group brain mask, the intersection of the participants’ fMRIPrep masks. The Fisher-*z* maps were smoothed at 6 mm FWHM. The group model of the hypothesis tests was then fitted with permutation inference (Freedman–Lane) and threshold-free cluster enhancement (Smith & Nichols, 2009; Winkler et al., 2014), with 5,000 permutations and family-wise error control from the maximum statistic. This was implemented in nilearn, whereas the registration named FSL randomise (Table III).

### E. Statistical analysis

Every confirmatory outcome was tested with the same registered model, an ordinary-least-squares ANCOVA (outcome ~ group + age + sex + mean FD). The *t* test of the group coefficient was the confirmatory decision. Tests were two-tailed except H4a and H4b (caudate and putamen), which were one-tailed for higher connectivity in users. This was the direction of the acute effect without global signal regression in Girn et al. (2026). H4c (thalamus) was registered as a null-replication test with the Bayes factor as its primary quantity. *p* values were corrected with the Benjamini–Hochberg procedure (Benjamini & Hochberg, 1995) within each family: {H1a, H1b}, {H2a, H2b}, the five H3 seeds and {H4a, H4b, H4c}. They were not corrected across families, which concern distinct networks and structures (Rothman, 1990; Rubin, 2021). In each sensitivity variant, the same families were corrected separately. A permutation test of the same group coefficient was reported next to each ANCOVA. It shuffled the group labels with the covariates fixed (10,000 permutations, seed 42; Winkler et al., 2014).

Each test was also reported with three further quantities. The first was Cohen’s *d* (users minus non-users, pooled SD) and its 95% confidence interval, from the large-sample standard error of *d* and the *t* distribution with *n* − 2 degrees of freedom (pingouin). The second was a Jeffreys–Zellner–Siow Bayes factor for the group difference (Rouder et al., 2009), integrated numerically over Cauchy priors of scale 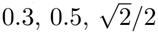 and 1 on the standardised effect. The text reports the scale 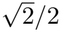, and the one-tailed tests use the half-Cauchy prior on *δ >* 0 (Morey & Wagenmakers, 2014). The third was two one-sided tests (TOST) of equivalence within *±*0.5 pooled SD (Lakens, 2017). Supplementary Section S3 defines the Bayes factor and the TOST. The effect size, Bayes factors and TOST use the unadjusted group difference, and only the ANCOVA and permutation *p* are covariate-adjusted. By the registered interpretation rule, a corrected *p <* 0.05 in the direction of the acute literature counts as persistence of the acute signature, and the opposite direction as a compensatory or rebound effect. A BF_01_ above 3 is moderate and above 10 strong evidence against a trait-level effect, and the registered rule calls lower values inconclusive. It does not name evidence for an effect, which we read symmetrically: a BF_10_ above 3, that is a BF_01_ below 1/3, is moderate evidence for a difference. A significant TOST, with both one-sided tests at *α* = 0.05, means that the effect is smaller than *d* = 0.5. With *N* = 67 fixed by the dataset, power was 52% for *d* = 0.5 and 81% for *d* = 0.7 (two-tailed *α* = 0.05). The registration gave 56% and 86%, values that do not match its own smallest detectable effect of about *d* = 0.7, so we recomputed them. The smallest effect detectable with 80% power was *d* = 0.70, and *d* = 0.72 for the primary sample of 64.

Registered sensitivity analyses re-ran all confirmatory models with lifetime meditation hours as an additional covariate. They also checked for influential observations, participants whose internally studentised ANCOVA residual exceeded 3.5 in absolute value, which would have triggered a rerun without them. Four cohort variants, not registered, are reported alongside. The first is the full sample at the first-pass threshold (*N* = 67, FD 0.5 mm). The second and third are a cohort without the five participants flagged by a visual review of carpet plots, at FD 0.5 and 0.3 mm (*N* = 62). The review flagged a mean FD ≥ 0.2 mm or a single-volume FD ≥ 5 mm. The review preceded any group result, and three of the five are also removed by the registered rule at 0.3 mm. The fourth is the primary cohort without the two users whose runs were not corrected for susceptibility distortion (*N* = 62). A further variant, also not registered, kept the primary cohort and added one regressor for each initial volume that fMRIPrep marks as non-steady-state. The registered confound model has no such regressor, so these volumes, eight in seven participants, remained in the primary analysis. Analyses were run in Python 3.11 with nilearn 0.14.1, SciPy 1.17, statsmodels 0.15, pingouin 0.7 and bctpy 0.6.1. The environment specification, the code and the derived results are in the analysis repository (Data and code availability).

### F. Exploratory analyses

Six registered exploratory analyses used the primary cohort and, for group comparisons, the confirmatory model, with FDR within each analysis and no correction across them. E1 computed graph measures on the weighted positive graph of each participant, with negative edges and the diagonal set to zero, using the Brain Connectivity Toolbox (Rubinov & Sporns, 2010). The measures were the modularity *Q* of a consensus partition from 100 Louvain runs (Blondel et al., 2008; Lancichinetti & Fortunato, 2012), global efficiency with edge lengths 1*/w*, mean node strength, and the mean participation coefficient over the a priori 17-network partition (Supplementary Section S3). The same measures at 10% edge density were a sensitivity analysis. E2 compared the participation coefficient averaged over the DN_A parcels and over the Default A, B and C parcels (37 parcels; Supplementary Table S2). E5 compared the between-network connectivity of the pairs in which Girn et al. (2026) found the acute transmodal–unimodal effect: DN_A–VIS_B, DN_A–SMN_B and FPN_A–SMN_B. Here VIS_B is the peripheral visual network, and FPN_A is control subnetwork A, part of the CON of H2. The mean of the three pairs was the primary outcome, followed by each pair. E5 also compared a broader set, the default and control subnetworks A and B against the central and peripheral visual and somatomotor A and B subnetworks, with and without the dorsal attention subnetworks on the unimodal side. E6 repeated H4c for the ventral (ventral anterior, ventral lateral anterior and posterior, ventral posterolateral) and dorsal (anteroventral, mediodorsal, pulvinar) nucleus groups of the registered thalamic atlas (Saranathan et al., 2021). Its masks were resampled to the BOLD grid by trilinear interpolation sampled at voxel centres and thresholded at 0.5, which is close to nearest-neighbour sampling. As an added analysis, E6 was also run for the corresponding groups of the Tian S3 parcellation (Tian et al., 2020) used by Girn et al. (2026).

E3 (users) and E4 (full sample) correlated the registered connectivity indices (H1a, H2a, H2b, H4a, H4b, H4c) with lifetime psychedelic experiences and meditation hours. E3 also used the two PIQ scales. Both reported Spearman’s *ρ*, as registered, and a partial Spearman’s *ρ* controlling for age, sex and mean FD, with FDR over all pairs of each analysis.

### G. Deviations from the preregistration

Four analyses depart from the registered text (Table III). Implementation choices the registered text left open, and analyses added beyond it, are listed in Supplementary Table S1. The report follows the COBIDAS recommendations for MRI studies (Nichols et al., 2017); Supplementary Table S22 gives the place of each item in the article.

### H. Use of AI tools

We used Claude (Anthropic) as an assistant for coding and language editing. All code was reviewed and tested by the authors, every reported number is generated from the analysis outputs, and the authors take full responsibility for the content.

## DATA AND CODE AVAILABILITY

The analysis code, the registered text, the record of every analytic decision and the list of deviations are publicly available in a version-controlled repository with a pinned software environment (https://github.com/human-network-lab/psychedelics-rs-fc; MIT licence; version 1.0 archived at https://doi.org/10.5281/zenodo.24748474), which regenerates the results tables and figures of this article from the preprocessed data with the commands in its README. All parcellations are public except the thalamic atlas of Saranathan et al. (2021), which its authors provide on request (https://doi.org/10.5281/zenodo.5499504).

Participant-level derivatives, including the connectivity values entering every test, the group maps and group membership under pseudonymous identifiers, will be deposited with a DOI in RODBUK, the open research data repository of Kraków universities. The preprocessed resting-state images, on which all analyses were run, will be available through Public nEUro under a data use agreement, because brain images are special category data under the General Data Protection Regulation (GDPR). The access procedure will be described in the repository record.

## ACKNOWLEDGMENTS

This study was funded by the National Science Centre, Poland (grant no. 2020/39/O/HS6/01545). The Centre for Brain Research is supported as a flagship project by the Future Society Priority Research Area and the Quality of Life Priority Research Area under the Strategic Programme of Excellence Initiative at the Jagiellonian University. KF was supported by the Excellence Initiative— Research University programme awarded to the Nicolaus Copernicus University in Toruń. We thank Karolina Broniszewska for assistance in data collection and Aleksandra Psyllos for her contribution to early discussions of the analysis.

## AUTHOR CONTRIBUTIONS

PO, AD and MB designed and preregistered the original study and collected the data; MB acquired funding. KF designed the resting-state analysis and wrote its preregistration, with input from IA-S, MB and AD. KF implemented the analysis pipeline and analysed the data; IA-S contributed to motion quality control. KF wrote the manuscript, and IA-S wrote parts of the Discussion. All authors revised the manuscript and approved the final version.

