## Supplementary Information for "Resting-state functional connectivity in naturalistic psychedelic users"

### Supplementary Information: Resting-state functional connectivity in naturalistic psychedelic users

(Dated: November 28, 2026)

#### S1. IMPLEMENTATION CHOICES AND ADDED ANALYSES

**TABLE S1.** Implementation choices the registered text leaves open, and analyses added beyond it. The four deviations from the registered text are listed in the main text (Methods). Record: decision note in `docs/decisions/` of the analysis repository, written when the choice was made. The parcel-level definitions of the seeds and the list of target regions are in the analysis plan committed to the analysis repository on the day of registration (`preregistration/preregistration_amendment.md`, §4.2). PIQ, Psychological Insight Questionnaire (AMP, avoidance and maladaptive patterns; GAP, goals and adaptive patterns); JZS, Jeffreys–Zellner–Siow; TOST, two one-sided tests.

| Point | Implementation | Record |
| --- | --- | --- |
| *Implementation choices* | | |
| Band-pass filter, 0.008–0.1 Hz, “applied simultaneously with confound regression in a single GLM step” | High-pass side: the fMRIPrep cosine drift regressors (128 s cutoff, $\approx 0.008$ Hz) in the confound matrix. Low-pass side: a Butterworth filter at 0.1 Hz applied to data and confounds in the same nilearn cleaning step, followed by one regression | – |
| Cortical seeds (mPFC, PCC, dACC, DLPFC) | Schaefer 200 parcels of the named network within the named region (Table S2) | 013 |
| H1b seed signals | Mean of the time series of the seed’s parcels, each parcel weighted equally | 013 |
| 7-network labels for H2 | Labels of the same parcels in the Schaefer 200 7-network atlas; the 17-network names collapsed into their 7-network families as a sensitivity analysis with its own FDR family (Table S6) | 013 |
| Meditation covariate | Lifetime meditation in hours (`Meditation_index` of Orłowski et al., 2026), untransformed | 014 |
| Cohen’s $d$, Bayes factor, TOST | Computed on the unadjusted group difference; the ANCOVA and the permutation test are covariate-adjusted | 006 |
| Permutation test | Group labels shuffled with the covariates fixed (Draper–Stoneman), 10,000 permutations, seed 42 | 006 |
| Bayes factor | H4a and H4b: one-sided JZS Bayes factor (half-Cauchy prior on $\delta > 0$), the two-sided one alongside (Table S6). $\mathrm{BF}_{10} > 3$ read as moderate evidence for a difference, which the registered rule does not name (Methods) | 005, – |
| E1 “thresholded” graph | Weighted graph of the positive Fisher-$z$ edges (negative edges and the diagonal set to zero); 10% edge density as a sensitivity analysis; modularity of a Louvain consensus partition | 014 |
| E1 “mean FC” | Mean node strength of the weighted positive graph | 014 |
| E3–E4 behavioural variables (“full list specified in the analysis plan”) | Lifetime number of psychedelic experiences, PIQ AMP and GAP (users only), lifetime meditation hours; partial Spearman correlations add age, sex and mean FD | 014 |
| E3–E4 sample | $N = 32$ users (E3) and $N = 64$ (E4) instead of the registered 33 and 67, following the primary cohort | 011 |
| E5 outcomes | Mean of the three pairs of Girn et al. (2026) as the primary outcome; the three pairs; a broad transmodal $\times$ unimodal set with and without the dorsal attention networks | 014 |
| E6 ventral and dorsal thalamus | Saranathan et al. (2021) atlas: ventral = VA, VLa, VLP, VPL; dorsal = AV, MD, Pul | 014 |
| *Added analyses (not registered)* | | |
| Full sample at the first-pass threshold | FD 0.5 mm, $N = 67$; sensitivity variant of H1–H4 (Table S9) | 011 |
| Cohort without the five flagged participants ($N = 62$) | Five participants with mean FD $\geq 0.2$ mm or single-volume FD $\geq 5$ mm excluded, at FD 0.5 and 0.3 mm; sensitivity variants of H1–H4 (Table S9) | 009, 011 |
| Without two uncorrected runs | Two users without distortion correction excluded, $N = 62$ (Table S9) | 017 |
| Without the initial non-steady-state volumes | One regressor for each initial volume marked as non-steady-state by fMRIPrep (eight volumes in seven participants), $N = 64$ (Table S9) | 020 |
| Atlases in the template space of the data | Schaefer 200 and Harvard–Oxford in MNI152NLin2009cAsym (TemplateFlow); sensitivity variant of H1–H4 after an overlap check with a rule fixed in advance (Tables S9 and S12) | 019 |
| H4a and H4b two-tailed | Reported alongside the registered one-tailed tests (Table S6) | 005 |
| H3 with overlapping voxels | Voxels shared by a seed and a target kept in both (Table S6) | 010 |
| H3 per-target effect sizes | Unadjusted Cohen’s $d$ for each seed–target pair, descriptive (Table S7) | – |
| E6 with the Tian S3 parcellation | Thalamic parcellation of Tian et al. (2020), as used by Girn et al. (2026) (Table S21) | 014 |
| E3–E4 with the analysis plan’s indices | H1b, the five H3 seeds and the E5 mean from the analysis plan; own FDR family (Table S18) | 016 |
| Emotional reactivity (PERS-S) | By group (main text, Table 1) and against the five H3 seeds; own FDR family (Table S19) | 016 |

### S2. SEEDS, TARGETS AND NETWORKS

**TABLE S2.** Seeds, networks and H3 target regions. (a) Seeds. A cortical seed is the set of Schaefer parcels with the given 17-network subnetwork and region names, in both hemispheres; in the Power 264 version, it is the set of 5-mm spheres whose centre lies in one of its Schaefer 200 parcels. Subcortical seeds are the left and right Harvard–Oxford subcortical labels at 50% probability, merged, and are the same in all three versions. Voxels: 3-mm voxels on the BOLD grid. (b) Networks: number of Schaefer parcels (Power 264: spheres). For H2, each parcel takes its label in the Schaefer 7-network atlas (primary) or the 7-network family of its 17-network name (sensitivity); the two assign 31 of the 200 parcels differently. (c) H3 targets: Harvard–Oxford cortical labels at 50% probability (amygdala: subcortical atlas) and the voxels each target shares with the Schaefer 200 seeds. In the primary analysis, shared voxels belong to the seed only (Table S6 for the version that keeps them in both); the amygdala seed is not correlated with the amygdala target. [a]Schaefer 400 has no ContB_PFCl parcel.

*(a) Seeds*

| | | Schaefer 200 | | Schaefer 400 | | Power 264 | |
|---|---|---|---|---|---|---|---|
| Seed | Labels | parcels | voxels | parcels | voxels | spheres (voxels) | Used in |
| mPFC | DefaultA_PFCm | 6 | 1303 | 12 | 1462 | 9 (174) | H1b, H3 |
| PCC | DefaultA_pCunPCC | 4 | 784 | 12 | 902 | 5 (88) | H1b, H3 |
| dACC | SalVentAttnA_FrMed | 4 | 761 | 7 | 610 | 7 (120) | H3 |
| DLPFC | ContA_PFCl, ContB_PFCl, ContB_PFCld | 9 | 1954 | 12[a] | 1413 | 9 (184) | H3 |
| Amygdala | Amygdala | | 163 | | 163 | (163) | H3 |
| Caudate | Caudate | | 268 | | 268 | (268) | H4a |
| Putamen | Putamen | | 450 | | 450 | (450) | H4b |
| Thalamus | Thalamus | | 688 | | 688 | (688) | H4c |

*(b) Networks*

| Network | Used in | Schaefer 200 | Schaefer 400 | Power 264 |
|---|---|---|---|---|
| DN_A (DefaultA) | H1a | 14 | | |
| DefaultA, B and C | E2 | 14 + 17 + 6 | | |
| DMN / CON / SN, 7-network atlas labels | H2 | 46 / 30 / 22 | | |
| DMN / CON / SN, collapsed 17-network names | H2 sensitivity | 43 / 37 / 26 | | |
| SMN_B (SomMotB) | H4 targets | 15 | 31 | 16 |

*(c) H3 targets and their overlap with the seeds (Schaefer 200)*

| | | | Voxels shared with seed | | | |
|---|---|---|---|---|---|---|
| Target | Harvard–Oxford labels | Voxels | mPFC | PCC | dACC | DLPFC |
| ACC | Cingulate gyrus, anterior division | 462 | 120 | 15 | 105 | – |
| FMC | Frontal medial cortex | 160 | 38 | – | – | – |
| Frontal pole | Frontal pole | 2954 | 418 | – | – | 14 |
| MFG | Middle frontal gyrus | 443 | – | – | – | 348 |
| Fusiform | Temporal fusiform, anterior and posterior; temporal occipital fusiform; occipital fusiform | 563 | – | – | – | – |
| Parahippocampal | Parahippocampal gyrus, anterior and posterior | 264 | – | – | – | – |
| Amygdala | Amygdala (subcortical) | 163 | – | – | – | – |

### S3. DEFINITIONS OF THE MEASURES

This section defines the quantities whose computation involves a choice beyond the textbook formula: the Bayes factor, the equivalence test and the graph measures of E1 and E2. Each definition follows the code of the analysis repository (`src/psychedelics_rs_fc/stats.py` and `graph.py`).

*a. Bayes factor.* For each test, $t$ is the two-sample Student $t$ statistic of the unadjusted outcome values, with $\nu = n_{\mathrm{u}} + n_{\mathrm{n}} - 2$ degrees of freedom and $n_{\mathrm{eff}} = n_{\mathrm{u}} n_{\mathrm{n}}/(n_{\mathrm{u}} + n_{\mathrm{n}})$, where $n_{\mathrm{u}}$ and $n_{\mathrm{n}}$ are the numbers of users and non-users. The Jeffreys–Zellner–Siow Bayes factor for a group difference (Rouder et al., 2009) is

$$\mathrm{BF}_{10} = \frac{\int f_\nu\big(t \mid \delta\sqrt{n_{\mathrm{eff}}}\big)\, \pi(\delta)\, \mathrm{d}\delta}{f_\nu(t \mid 0)}, \qquad \mathrm{BF}_{01} = 1/\mathrm{BF}_{10}, \tag{1}$$

where $f_\nu(\cdot \mid \lambda)$ is the density of the noncentral $t$ distribution with noncentrality $\lambda$ and $\delta$ is the standardised effect. For two-tailed tests, the prior $\pi(\delta)$ is a Cauchy distribution centred on zero with scale $r \in \{0.3, 0.5, \sqrt{2}/2, 1\}$. For the one-tailed tests H4a and H4b, it is the same Cauchy distribution restricted to $\delta > 0$ and doubled there (Morey & Wagenmakers, 2014). The integral is evaluated numerically.

*b. Equivalence test.* With $s_{\mathrm{p}}$ the pooled standard deviation of the unadjusted outcome values, the equivalence bound is $\Delta = 0.5\, s_{\mathrm{p}}$. Two one-sided Student $t$ tests examine $H_{0,1}\colon \mu_{\mathrm{u}} - \mu_{\mathrm{n}} \leq -\Delta$ and $H_{0,2}\colon \mu_{\mathrm{u}} - \mu_{\mathrm{n}} \geq \Delta$ (Lakens, 2017), and

$$p_{\mathrm{TOST}} = \max(p_1, p_2). \tag{2}$$

An effect counts as equivalent to zero within $d = \pm 0.5$ when $p_{\mathrm{TOST}} < 0.05$.

*c. Graph measures.* For each participant, the graph has the $N = 200$ Schaefer parcels as nodes and weights $w_{ij} = \max(z_{ij}, 0)$, where $z_{ij}$ is the Fisher-$z$ connectivity of parcels $i$ and $j$; the diagonal is zero and the weights are not rescaled. The strength of node $i$ is $s_i = \sum_j w_{ij}$, and mean strength averages it over nodes. Modularity is

$$Q = \frac{1}{2m} \sum_{i,j} \left( w_{ij} - \frac{s_i s_j}{2m} \right) \delta(c_i, c_j), \qquad 2m = \sum_{i,j} w_{ij}, \tag{3}$$

where $c_i$ is the community of node $i$ in a consensus partition (Lancichinetti & Fortunato, 2012), and $\delta(c_i, c_j)$ is 1 when two nodes share a community and 0 otherwise. The Louvain algorithm (Blondel et al., 2008) with resolution 1 was run 100 times. The agreement matrix of these partitions, which holds the fraction of runs in which two nodes share a community, was thresholded at 0.5 and partitioned again by 100 Louvain runs. This step was repeated until all runs gave the same partition. The participation coefficient of node $i$ (Rubinov & Sporns, 2010) is

$$P_i = 1 - \sum_{k=1}^{17} \left( \frac{s_{ik}}{s_i} \right)^2, \qquad s_{ik} = \sum_{j \in k} w_{ij}, \tag{4}$$

where $k$ runs over the 17 networks of the Schaefer atlas, an a priori partition and not the one found by the Louvain algorithm. E1 reports $P_i$ averaged over all nodes, and E2 averages it over the DN_A parcels and over the Default A, B and C parcels. Global efficiency (Rubinov & Sporns, 2010) is

$$E = \frac{1}{N(N-1)} \sum_{i \neq j} \frac{1}{d_{ij}}, \tag{5}$$

where $d_{ij}$ is the length of the shortest path between nodes $i$ and $j$, with the length of each edge set to $1/w_{ij}$. In the sensitivity analysis at 10% density, only the strongest 10% of edges were kept before the same measures were computed.

### S4. SAMPLE MATCHING, MOTION AND QC–FC

**TABLE S3.** Variables on which the original study matched the groups (Orłowski et al., 2026), in the primary cohort ($N = 64$; 32 users, 32 non-users), from the published participant table (OSF 46gmu). Higher education: a bachelor's degree or higher. City over 500,000: place of residence. AUDIT-C and CUDIT-R: Alcohol Use Disorders Identification Test–Consumption and Cannabis Use Disorders Identification Test–Revised, median (interquartile range). Lifetime uses: number of occasions, median (interquartile range). $p$: $\chi^2$ test (education, residence) or Mann–Whitney $U$ test (all others). Age, sex and meditation are in the main text, Table I.

| | Users | Non-users | $p$ |
|---|---|---|---|
| Higher education, $n$ | 24 | 21 | 0.584 |
| City over 500,000, $n$ | 18 | 20 | 0.799 |
| AUDIT-C | 2.5 (3.0) | 4.0 (2.2) | 0.106 |
| CUDIT-R | 3.0 (3.5) | 3.0 (3.2) | 0.260 |
| Lifetime uses of other substances | | | |
| stimulants | 1.0 (3.2) | 0.0 (4.0) | 0.303 |
| empathogens | 3.5 (5.5) | 1.0 (6.2) | 0.132 |
| dissociatives | 0.0 (1.0) | 0 | 0.161 |

**TABLE S4.** Motion quality control along the registered threshold path. At each framewise displacement (FD) threshold, volumes above it and the following volume are flagged and regressed out, and participants with more than 30% of volumes flagged are excluded. Flagged volumes: number per retained participant, mean (SD) by group, the registered measure of the loss of temporal degrees of freedom; %: mean share over all retained participants. $\rho$: Spearman correlation between participants' mean connectivity and mean FD, the registered QC–FC criterion. QC–FC edges: share of the 19,900 edges whose connectivity correlates with mean FD across participants (Spearman, $p < 0.05$ uncorrected); distance $r$: Pearson correlation of these edge-wise correlations with the Euclidean distance between parcel centroids. Welch $p$: group comparison of mean FD. The primary analysis uses FD 0.3 mm; at FD 0.2 mm only motion quality control was computed, and at 0.15 mm the 30% rule would leave only 34 participants.

| | | | Flagged volumes | | | Mean FC–mean FD | | QC–FC edges | | | |
|---|---|---|---|---|---|---|---|---|---|---|---|
| FD (mm) | $N$ (users / non-users) | Excluded | users | non-users | % | $\rho$ | $p$ | % | distance $r$ | $p$ | Welch $p$ |
| 0.5 | 67 (33 / 34) | 0 | 4.3 (11.3) | 8.2 (25.5) | 1.3 | 0.39 | 0.001 | 14.1 | −0.127 | $< 0.001$ | 0.99 |
| 0.3 | 64 (32 / 32) | 3 | 12.6 (24.9) | 9.7 (19.0) | 2.2 | 0.33 | 0.009 | 9.6 | −0.035 | $< 0.001$ | 0.58 |
| 0.2 | 57 (28 / 29) | 10 | 40.9 (42.3) | 40.4 (46.9) | 8.1 | 0.32 | 0.016 | 6.0 | −0.027 | $< 0.001$ | 0.70 |

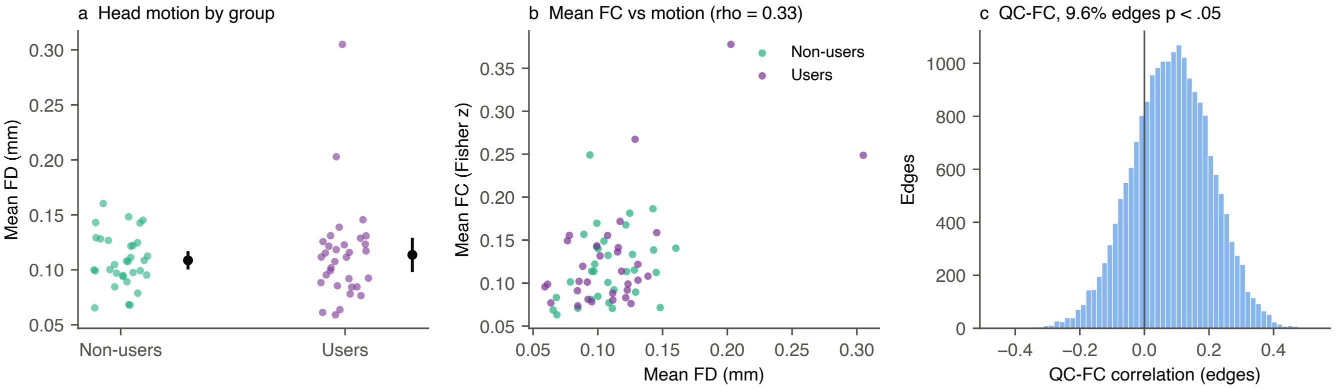


**FIGURE S1.** Head motion and its relation to connectivity in the primary analysis (FD 0.3 mm, $N = 64$). (a) Mean FD of each participant by group, with the group mean and its 95% confidence interval (black). (b) Mean connectivity (the mean of the Fisher-$z$ matrix) against mean FD; their Spearman correlation is the registered QC–FC criterion. (c) Distribution of the edge-wise QC–FC correlations (Spearman correlation between each edge's connectivity and mean FD across participants); 9.6% of edges have $p < 0.05$ (uncorrected).

### S5. CONFIRMATORY TESTS IN FULL

**TABLE S5.** All registered confirmatory tests in the primary analysis (FD 0.3 mm, $N = 64$; 32 users, 32 non-users). $M$: mean outcome per group (Fisher $z$). $d$: Cohen's $d$ (users − non-users, pooled SD) with its 95% confidence interval, on the unadjusted group difference. $t$ (59 degrees of freedom) and $p$: group coefficient of the ANCOVA with age, sex and mean FD; $p_{\mathrm{FDR}}$: Benjamini–Hochberg within the hypothesis family ({H1a, H1b}, {H2a, H2b}, the five H3 seeds, {H4a, H4b, H4c}), the confirmatory decision. $p_{\mathrm{perm}}$: permutation test of the same coefficient (10,000 permutations), uncorrected. $\mathrm{BF}_{01}$: Jeffreys–Zellner–Siow Bayes factor for the null at the four registered prior scales $r$; the main text reports $r = \sqrt{2}/2$. TOST $p$: the larger of the two one-sided tests of equivalence within $d = \pm 0.5$. $^{\dagger}$One-tailed test for higher coupling in users, with the one-sided Bayes factor (half-Cauchy prior on $\delta > 0$).

| | $M$ | | | | | | | $\mathrm{BF}_{01}$, $r =$ | | | | |
|---|---|---|---|---|---|---|---|---|---|---|---|---|
| Test | users | non-users | $d$ [95% CI] | $t$ | $p$ | $p_{\mathrm{FDR}}$ | $p_{\mathrm{perm}}$ | 0.3 | 0.5 | $\sqrt{2}/2$ | 1 | TOST $p$ |
| H1a within-DN_A | 0.487 | 0.431 | 0.40 [−0.11, 0.90] | 1.75 | 0.084 | 0.163 | 0.084 | 0.98 | 1.14 | 1.36 | 1.70 | 0.341 |
| H1b mPFC–PCC | 0.826 | 0.750 | 0.30 [−0.20, 0.81] | 1.41 | 0.163 | 0.163 | 0.167 | 1.35 | 1.70 | 2.10 | 2.71 | 0.218 |
| H2a DMN–CON | 0.091 | 0.064 | 0.34 [−0.16, 0.85] | 1.42 | 0.161 | 0.322 | 0.160 | 1.19 | 1.45 | 1.76 | 2.24 | 0.268 |
| H2b DMN–SN | −0.058 | −0.073 | 0.16 [−0.34, 0.66] | 0.50 | 0.620 | 0.620 | 0.625 | 1.86 | 2.53 | 3.26 | 4.35 | 0.092 |
| H3 amygdala | 0.184 | 0.131 | 0.58 [0.07, 1.09] | 2.27 | 0.027 | 0.045 | 0.027 | 0.39 | 0.39 | 0.42 | 0.49 | 0.625 |
| H3 dACC | 0.001 | 0.005 | −0.03 [−0.53, 0.47] | −0.30 | 0.768 | 0.768 | 0.767 | 2.11 | 2.96 | 3.90 | 5.27 | 0.031 |
| H3 DLPFC | 0.178 | 0.122 | 0.39 [−0.11, 0.89] | 1.53 | 0.131 | 0.164 | 0.134 | 1.01 | 1.18 | 1.41 | 1.77 | 0.330 |
| H3 mPFC | 0.330 | 0.241 | 0.68 [0.17, 1.19] | 2.72 | 0.009 | 0.043 | 0.008 | 0.20 | 0.18 | 0.19 | 0.21 | 0.763 |
| H3 PCC | 0.319 | 0.239 | 0.58 [0.07, 1.09] | 2.37 | 0.021 | 0.045 | 0.021 | 0.39 | 0.39 | 0.42 | 0.49 | 0.623 |
| H4a caudate–SMN_B$^{\dagger}$ | −0.044 | 0.001 | −0.32 [−0.82, 0.18] | −1.32 | 0.904 | 0.977 | 0.906 | 3.89 | 5.92 | 8.08 | 11.20 | 0.238 |
| H4b putamen–SMN_B$^{\dagger}$ | 0.192 | 0.202 | −0.06 [−0.56, 0.44] | −0.21 | 0.581 | 0.977 | 0.593 | 2.44 | 3.50 | 4.66 | 6.34 | 0.043 |
| H4c thalamus–SMN_B | 0.094 | 0.097 | −0.02 [−0.52, 0.48] | −0.03 | 0.977 | 0.977 | 0.978 | 2.11 | 2.97 | 3.91 | 5.29 | 0.029 |

**TABLE S6.** Alternative specifications of the confirmatory tests, each corrected within its own copy of the family; columns as in Table S5, with $\mathrm{BF}_{01}$ at $r = \sqrt{2}/2$. H2: each parcel labelled by the 7-network family of its 17-network name instead of its label in the 7-network atlas. H3: voxels shared by a seed and a target kept in both regions; the amygdala seed shares no voxel with its six targets, so its row equals the primary test. H4: H4a and H4b two-tailed, with two-sided Bayes factors; H4c is two-tailed in both versions and equals the primary test.

| | $M$ | | | | | | | | |
|---|---|---|---|---|---|---|---|---|---|
| Test | users | non-users | $d$ [95% CI] | $t$ | $p$ | $p_{\mathrm{FDR}}$ | $p_{\mathrm{perm}}$ | $\mathrm{BF}_{01}$ | TOST $p$ |
| *H2, 7-network families of the 17-network names* | | | | | | | | | |
| H2a DMN–CON | 0.095 | 0.068 | 0.36 [−0.14, 0.87] | 1.47 | 0.146 | 0.292 | 0.146 | 1.63 | 0.291 |
| H2b DMN–SN | −0.030 | −0.043 | 0.16 [−0.34, 0.66] | 0.50 | 0.616 | 0.616 | 0.612 | 3.28 | 0.090 |
| *H3, shared voxels kept in seed and target* | | | | | | | | | |
| H3 amygdala | 0.184 | 0.131 | 0.58 [0.07, 1.09] | 2.27 | 0.027 | 0.045 | 0.027 | 0.42 | 0.625 |
| H3 dACC | 0.029 | 0.032 | −0.02 [−0.52, 0.48] | −0.28 | 0.781 | 0.781 | 0.783 | 3.90 | 0.030 |
| H3 DLPFC | 0.224 | 0.179 | 0.30 [−0.20, 0.81] | 1.19 | 0.238 | 0.298 | 0.242 | 2.11 | 0.217 |
| H3 mPFC | 0.402 | 0.319 | 0.61 [0.10, 1.12] | 2.47 | 0.017 | 0.045 | 0.015 | 0.33 | 0.670 |
| H3 PCC | 0.321 | 0.241 | 0.58 [0.07, 1.09] | 2.37 | 0.021 | 0.045 | 0.020 | 0.42 | 0.626 |
| *H4, all tests two-tailed* | | | | | | | | | |
| H4a caudate–SMN_B | −0.044 | 0.001 | −0.32 [−0.82, 0.18] | −1.32 | 0.191 | 0.574 | 0.191 | 1.96 | 0.238 |
| H4b putamen–SMN_B | 0.192 | 0.202 | −0.06 [−0.56, 0.44] | −0.21 | 0.837 | 0.977 | 0.841 | 3.81 | 0.043 |
| H4c thalamus–SMN_B | 0.094 | 0.097 | −0.02 [−0.52, 0.48] | −0.03 | 0.977 | 0.977 | 0.978 | 3.91 | 0.029 |

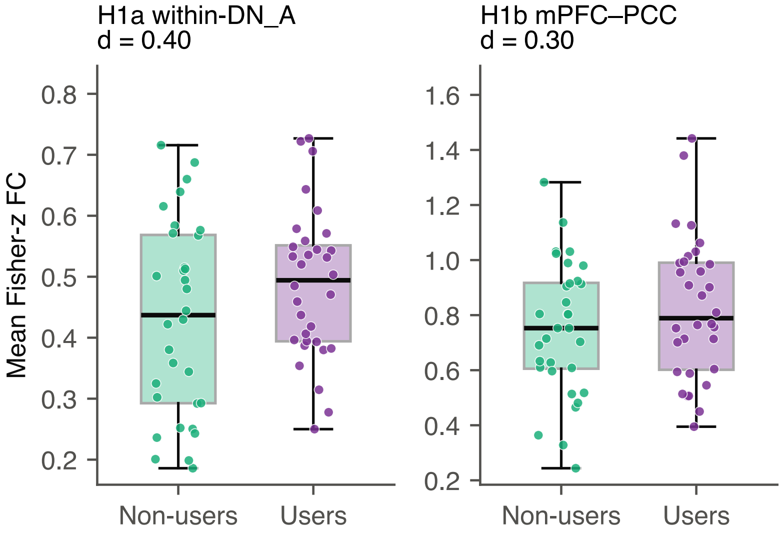


**FIGURE S2.** H1, within-default-mode connectivity ($N = 64$). Left, H1a: mean Fisher-$z$ connectivity over all pairs of DN_A parcels. Right, H1b: Fisher-$z$ correlation between the mPFC and PCC signals. Boxes: interquartile range with the median; whiskers to 1.5 times the interquartile range; points: participants. Above each panel: Cohen's $d$ (users − non-users); an asterisk would mark an FDR-corrected ANCOVA $p < 0.05$ (age, sex, mean FD). Statistics in Table S5.

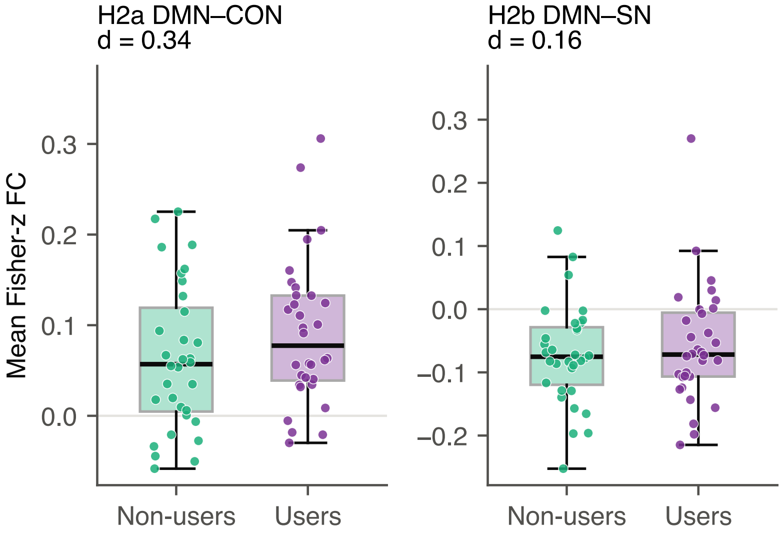


**FIGURE S3.** H2, connectivity of the default mode network with the control network (H2a, left) and the salience/ventral attention network (H2b, right): mean Fisher-$z$ connectivity over all parcel pairs between the two networks, with the Schaefer 7-network atlas labels. Plots as in Fig. S2; statistics in Table S5, the collapsed 17-network labelling in Table S6.

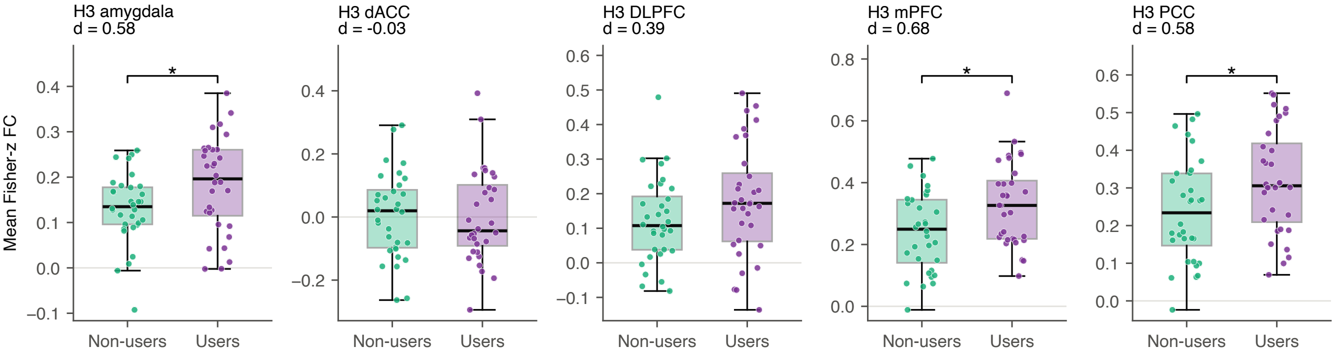


**FIGURE S4.** H3, seed-based connectivity of emotional-processing regions: for each seed, the mean Fisher-$z$ connectivity with its Harvard–Oxford target regions (seven; six for the amygdala seed), with shared voxels assigned to the seed. Plots as in Fig. S2; $*$ FDR-corrected ANCOVA $p < 0.05$ within the five seeds. Statistics in Table S5, the per-target effects in Table S7.

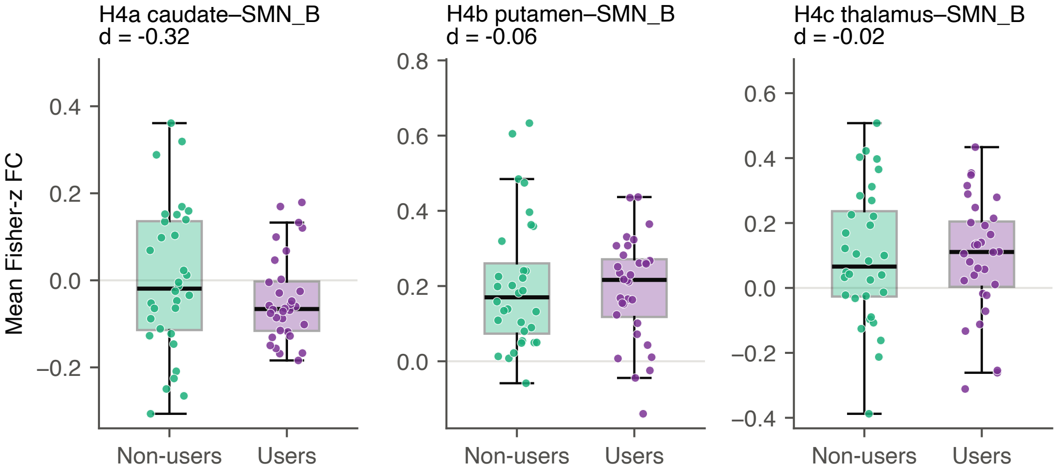


**FIGURE S5.** H4, subcortical–sensorimotor connectivity: mean Fisher-$z$ connectivity between the caudate (H4a), putamen (H4b) and thalamus (H4c) and the 15 SMN_B parcels. Plots as in Fig. S2. H4a and H4b were tested one-tailed for higher coupling in users; statistics in Table S5, the two-tailed versions in Table S6.

### S6. H3 IN DETAIL

**TABLE S7.** Group differences in H3 connectivity for each seed–target pair (primary analysis, $N = 64$): unadjusted Cohen's $d$ (users − non-users, pooled SD) of the Fisher-$z$ connectivity between the seed and the target, with voxels shared by a seed and a target assigned to the seed. Descriptive; no test per pair. The H3 outcome of each seed (Table S5) is the mean over its targets, and these values are shown on the brain in Fig. 3b of the main text. Targets as in Table S2c; the amygdala seed is not correlated with the amygdala target.

| Seed | ACC | FMC | Frontal pole | MFG | Fusiform | Parahippocampal | Amygdala |
| --- | --- | --- | --- | --- | --- | --- | --- |
| amygdala | 0.11 | 0.21 | 0.50 | 0.46 | 0.46 | −0.04 | – |
| dACC | 0.21 | 0.29 | −0.26 | −0.19 | −0.15 | 0.12 | −0.05 |
| DLPFC | 0.18 | 0.45 | 0.14 | 0.00 | −0.03 | 0.44 | 0.62 |
| mPFC | 0.29 | 0.26 | 0.37 | 0.49 | 0.58 | 0.45 | 0.18 |
| PCC | 0.34 | 0.23 | 0.36 | 0.39 | 0.29 | 0.55 | 0.22 |

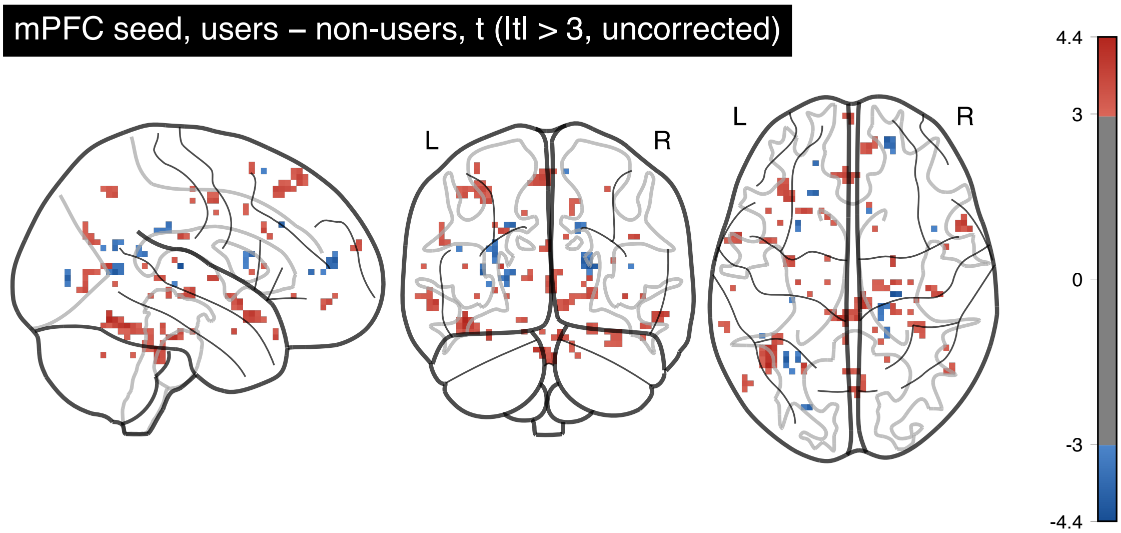


**FIGURE S6.** Whole-brain seed-to-voxel map for the mPFC seed ($N = 64$), the registered descriptive supplement to H3: $t$ statistic of the group difference (users − non-users) in the model of the hypothesis tests (age, sex, mean FD), shown at $|t| > 3$, uncorrected, for orientation only. No voxel survives family-wise error correction (Table S8).

**TABLE S8.** Whole-brain seed-to-voxel maps of the five H3 seeds ($N = 64$; descriptive, as registered). Each seed signal was correlated with every voxel of the group mask (the intersection of the participants' fMRIPrep brain masks, 58,503 voxels at 3 mm), the Fisher-$z$ maps were smoothed at 6 mm FWHM, and the group model of the hypothesis tests was fitted with permutation inference and threshold-free cluster enhancement (TFCE; 5,000 permutations, two-sided). $p_{\mathrm{FWE}}$: smallest family-wise-error-corrected $p$ in the map; voxels: number with $p_{\mathrm{FWE}} < 0.05$. Peak: voxel with the largest $|t|$, MNI coordinates in mm, and its Harvard–Oxford label at 25% probability. The mask includes white matter, where four of the five peaks lie, the dACC peak at its border with the posterior inferior temporal gyrus.

| Seed | $p_{\mathrm{FWE}}$ | Voxels | Peak $t$ | Peak MNI $(x, y, z)$ | Peak location |
| --- | --- | --- | --- | --- | --- |
| amygdala | 0.81 | 0 | −5.35 | 42, −9, −24 | right white matter |
| dACC | 0.82 | 0 | −4.07 | −48, −33, −18 | left white matter / inferior temporal gyrus, posterior |
| DLPFC | 0.85 | 0 | −4.31 | 36, −66, 0 | right white matter |
| mPFC | 0.20 | 0 | 4.41 | −42, −60, −15 | left temporal occipital fusiform cortex |
| PCC | 0.53 | 0 | −4.32 | −21, 24, 15 | left white matter |

### S7. SENSITIVITY AND ROBUSTNESS

**TABLE S9.** FDR-corrected ANCOVA $p$ of every confirmatory test in the primary analysis and its variants; bold, $p_{\mathrm{FDR}} < 0.05$. Primary: FD 0.3 mm, $N = 64$. + meditation: the registered sensitivity model with lifetime meditation hours as an additional covariate. $N = 67$: the full sample at the registered first-pass threshold (FD 0.5 mm; not registered). $N = 62$: the cohort without the five participants flagged by visual review for mean FD $\geq 0.2$ mm or a single-volume FD $\geq 5$ mm (30 users, 32 non-users), at FD 0.5 and 0.3 mm (not registered). No SDC: the primary cohort without the two users whose runs had no susceptibility distortion correction, $N = 62$ (30 users, 32 non-users; not registered). Initial volumes: the primary analysis with one regressor for each initial volume that fMRIPrep marks as non-steady-state, in seven participants (not registered). 2009c atlases: the registered atlases in the template space of the data, MNI152NLin2009cAsym from TemplateFlow, every test (not registered; overlap of the regions between the two spaces in Table S12). Schaefer 400 and Power 264: the registered parcellation robustness check, H3 and H4 only (Table S13). FDR within the hypothesis family as in the primary analysis; †one-tailed. Bayes factors and equivalence tests of the same variants are in Tables S10 and S11. The influential-observation check flagged no participant (Table S14), so its results equal the primary analysis.

| | | | Cohort | | | | | Atlases | | |
|---|---|---|---|---|---|---|---|---|---|---|
| Test | Primary | + meditation | $N = 67$ FD 0.5 | $N = 62$ FD 0.5 | $N = 62$ FD 0.3 | No SDC | Initial volumes | 2009c atlases | Schaefer 400 | Power 264 |
| H1a within-DN_A | 0.163 | 0.090 | 0.532 | 0.203 | 0.153 | 0.159 | 0.156 | 0.118 | – | – |
| H1b mPFC–PCC | 0.163 | 0.090 | 0.532 | 0.203 | 0.153 | 0.244 | 0.156 | 0.159 | – | – |
| H2a DMN–CON | 0.322 | 0.291 | 0.231 | 0.333 | 0.383 | 0.185 | 0.342 | 0.279 | – | – |
| H2b DMN–SN | 0.620 | 0.567 | 0.429 | 0.824 | 0.955 | 0.668 | 0.633 | 0.643 | – | – |
| H3 amygdala | **0.045** | **0.045** | **0.042** | 0.058 | 0.054 | 0.056 | **0.040** | **0.041** | **0.045** | 0.112 |
| H3 dACC | 0.768 | 0.749 | 0.975 | 0.575 | 0.426 | 0.820 | 0.719 | 0.537 | 0.775 | 0.744 |
| H3 DLPFC | 0.164 | 0.196 | 0.163 | 0.354 | 0.318 | 0.089 | 0.168 | 0.198 | 0.381 | 0.423 |
| H3 mPFC | **0.043** | **0.033** | **0.037** | 0.058 | 0.054 | **0.046** | **0.040** | **0.033** | **0.017** | 0.112 |
| H3 PCC | **0.045** | **0.045** | **0.042** | 0.058 | 0.054 | 0.056 | **0.040** | **0.033** | **0.045** | 0.112 |
| H4a caudate–SMN_B† | 0.977 | 0.997 | 0.884 | 0.928 | 0.983 | 0.919 | 0.938 | 0.929 | 0.963 | 0.685 |
| H4b putamen–SMN_B† | 0.977 | 0.997 | 0.884 | 0.928 | 0.983 | 0.919 | 0.938 | 0.929 | 0.963 | 0.685 |
| H4c thalamus–SMN_B | 0.977 | 0.997 | 0.884 | 0.928 | 0.983 | 0.919 | 0.938 | 0.929 | 0.963 | 0.685 |

**TABLE S10.** Bayes factors $\mathrm{BF}_{01}$ (evidence for no group difference; Cauchy prior scale $r = 0.707$) of every confirmatory test in the variants of Table S9. Values above 3 are moderate evidence for no difference, values below 1/3 moderate evidence for a difference. The Bayes factor uses the unadjusted group difference, so the meditation covariate leaves it as in the primary analysis (–).

| | | | Cohort | | | | | Atlases | | |
|---|---|---|---|---|---|---|---|---|---|---|
| Test | Primary | + meditation | $N = 67$ FD 0.5 | $N = 62$ FD 0.5 | $N = 62$ FD 0.3 | No SDC | Initial volumes | 2009c atlases | Schaefer 400 | Power 264 |
| H1a within-DN_A | 1.36 | – | 2.82 | 1.79 | 1.55 | 1.43 | 1.33 | 1.08 | – | – |
| H1b mPFC–PCC | 2.10 | – | 3.57 | 2.13 | 1.71 | 2.64 | 2.05 | 2.01 | – | – |
| H2a DMN–CON | 1.76 | – | 1.83 | 2.02 | 2.17 | 1.38 | 1.83 | 1.63 | – | – |
| H2b DMN–SN | 3.26 | – | 3.10 | 3.82 | 3.85 | 3.34 | 3.30 | 3.31 | – | – |
| H3 amygdala | 0.42 | – | 0.41 | 0.62 | 0.65 | 0.48 | 0.38 | 0.40 | 0.42 | 0.42 |
| H3 dACC | 3.90 | – | 3.99 | 3.33 | 2.90 | 3.86 | 3.87 | 3.62 | 3.90 | 3.85 |
| H3 DLPFC | 1.41 | – | 1.75 | 2.49 | 2.27 | 1.02 | 1.43 | 1.64 | 2.37 | 2.48 |
| H3 mPFC | 0.19 | – | 0.22 | 0.43 | 0.32 | 0.21 | 0.18 | 0.18 | 0.09 | 0.93 |
| H3 PCC | 0.42 | – | 0.60 | 0.71 | 0.63 | 0.54 | 0.40 | 0.31 | 0.47 | 0.81 |
| H4a caudate–SMN_B† | 8.08 | – | 6.19 | 7.86 | 8.53 | 8.45 | 8.13 | 8.73 | 8.17 | 4.79 |
| H4b putamen–SMN_B† | 4.66 | – | 5.50 | 4.37 | 4.43 | 4.76 | 4.79 | 4.30 | 3.83 | 2.31 |
| H4c thalamus–SMN_B | 3.91 | – | 3.99 | 3.85 | 3.82 | 3.77 | 3.90 | 3.70 | 3.91 | 3.71 |

**TABLE S11.** Equivalence tests (TOST $p$, bounds $d = \pm 0.5$) of every confirmatory test in the variants of Table S9; $p < 0.05$ means the groups are equivalent within the bounds. The test uses the unadjusted group difference, so the meditation covariate leaves it as in the primary analysis (–).

| | | | Cohort | | | | | Atlases | | |
|---|---|---|---|---|---|---|---|---|---|---|
| Test | Primary | + meditation | $N = 67$ FD 0.5 | $N = 62$ FD 0.5 | $N = 62$ FD 0.3 | No SDC | Initial volumes | 2009c atlases | Schaefer 400 | Power 264 |
| H1a within-DN_A | 0.341 | – | 0.129 | 0.270 | 0.312 | 0.336 | 0.346 | 0.402 | – | – |
| H1b mPFC–PCC | 0.218 | – | 0.065 | 0.219 | 0.283 | 0.156 | 0.225 | 0.230 | – | – |
| H2a DMN–CON | 0.268 | – | 0.246 | 0.235 | 0.215 | 0.345 | 0.256 | 0.289 | – | – |
| H2b DMN–SN | 0.092 | – | 0.103 | 0.039 | 0.033 | 0.086 | 0.089 | 0.087 | – | – |
| H3 amygdala | 0.625 | – | 0.613 | 0.555 | 0.542 | 0.608 | 0.642 | 0.633 | 0.625 | 0.625 |
| H3 dACC | 0.031 | – | 0.023 | 0.087 | 0.129 | 0.028 | 0.036 | 0.061 | 0.032 | 0.039 |
| H3 DLPFC | 0.330 | – | 0.258 | 0.173 | 0.201 | 0.428 | 0.325 | 0.288 | 0.183 | 0.170 |
| H3 mPFC | 0.763 | – | 0.726 | 0.633 | 0.690 | 0.758 | 0.772 | 0.770 | 0.846 | 0.442 |
| H3 PCC | 0.623 | – | 0.532 | 0.520 | 0.549 | 0.584 | 0.635 | 0.682 | 0.602 | 0.478 |
| H4a caudate–SMN_B[†] | 0.238 | – | 0.090 | 0.239 | 0.303 | 0.295 | 0.242 | 0.298 | 0.246 | 0.047 |
| H4b putamen–SMN_B[†] | 0.043 | – | 0.062 | 0.039 | 0.041 | 0.051 | 0.047 | 0.033 | 0.027 | 0.088 |
| H4c thalamus–SMN_B | 0.029 | – | 0.025 | 0.034 | 0.037 | 0.045 | 0.032 | 0.053 | 0.026 | 0.053 |

**TABLE S12.** Overlap of the confirmatory regions between the two template spaces of the atlases. The Schaefer 200 and Harvard–Oxford (50% threshold) atlases of the primary analysis come from nilearn in MNI152NLin6Asym; the same atlases in MNI152NLin2009cAsym, the space of the data, come from TemplateFlow (Ciric et al., 2022). Both versions were resampled to the 3 mm BOLD grid by nearest neighbour. Shared: the share of the primary region's voxels that lie in the MNI152NLin2009cAsym region. Dice: the Dice coefficient of the two versions. Reference: the share the primary region keeps when shifted by one voxel, mean over the six axis directions. The rule, committed before the overlap was measured, would have moved the analysis to the MNI152NLin2009cAsym atlases had any region shared less than its reference.

| | | Voxels | | | | |
|---|---|---|---|---|---|---|
| Region | Tests | NLin6Asym | 2009cAsym | Shared | Dice | Reference |
| DN_A | H1a | 3069 | 3334 | 0.84 | 0.80 | 0.77 |
| mPFC | H1b, H3 seed | 1303 | 1420 | 0.84 | 0.81 | 0.78 |
| PCC | H1b, H3 seed | 784 | 853 | 0.90 | 0.86 | 0.78 |
| DMN | H2a, H2b | 10007 | 10780 | 0.87 | 0.84 | 0.80 |
| CON | H2a | 5757 | 6099 | 0.85 | 0.82 | 0.77 |
| SN | H2b | 4028 | 4179 | 0.83 | 0.82 | 0.77 |
| dACC | H3 seed | 761 | 811 | 0.83 | 0.80 | 0.78 |
| DLPFC | H3 seed | 1954 | 2032 | 0.84 | 0.83 | 0.79 |
| Amygdala | H3 seed and target | 163 | 171 | 0.92 | 0.90 | 0.69 |
| Anterior cingulate | H3 target | 462 | 491 | 0.90 | 0.87 | 0.76 |
| Frontal medial cortex | H3 target | 160 | 169 | 0.88 | 0.85 | 0.73 |
| Frontal pole | H3 target | 2954 | 3275 | 0.88 | 0.83 | 0.80 |
| Middle frontal gyrus | H3 target | 443 | 592 | 0.85 | 0.72 | 0.66 |
| Fusiform gyrus | H3 target | 563 | 560 | 0.86 | 0.87 | 0.64 |
| Parahippocampal gyrus | H3 target | 264 | 271 | 0.90 | 0.89 | 0.57 |
| Caudate | H4a seed | 268 | 310 | 0.91 | 0.85 | 0.67 |
| Putamen | H4b seed | 450 | 500 | 0.95 | 0.90 | 0.74 |
| Thalamus | H4c seed | 688 | 756 | 0.97 | 0.92 | 0.82 |
| SMN_B | H4 target | 2416 | 2617 | 0.88 | 0.84 | 0.80 |

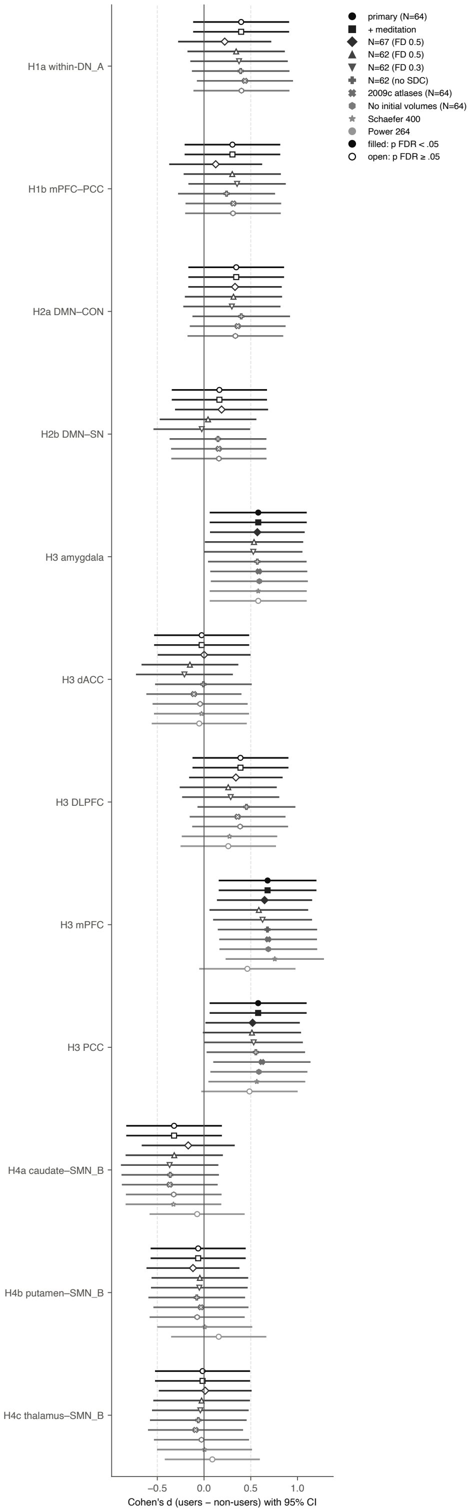


**FIGURE S7.** Effect sizes of the confirmatory tests across the variants of Table S9: Cohen's $d$ (users − non-users) with its 95% confidence interval, one symbol per variant; filled symbols, $p_{\mathrm{FDR}} < 0.05$. Dashed lines at $d = \pm 0.5$, the smallest effect size of interest. Schaefer 400 and Power 264 apply to H3 and H4 only; the amygdala, caudate, putamen and thalamus seeds are the same in every parcellation.

**TABLE S13.** H3 and H4 with the two registered robustness parcellations ($N = 64$); columns as in Table S6, FDR within each family and parcellation. Schaefer 400: cortical seeds and SMN_B defined by the label rules of the primary analysis on the 400-parcel atlas. Power 264: 5 mm spheres of the 264 regions of Power et al. (2011), a cortical seed being the spheres whose centres lie in its Schaefer 200 parcels. The amygdala, caudate, putamen and thalamus seeds come from the Harvard–Oxford atlas in every version, so the amygdala row repeats the primary values; only its $p_{\mathrm{FDR}}$ changes with the rest of the family. $^{\dagger}$One-tailed, with the one-sided Bayes factor.

| | $M$ | | | | | | | | |
|---|---|---|---|---|---|---|---|---|---|
| Test | users | non-users | $d$ [95% CI] | $t$ | $p$ | $p_{\mathrm{FDR}}$ | $p_{\mathrm{perm}}$ | $\mathrm{BF}_{01}$ | TOST $p$ |
| *Schaefer 400 (17 networks)* | | | | | | | | | |
| H3 amygdala | 0.184 | 0.131 | 0.58 [0.07, 1.09] | 2.27 | 0.027 | 0.045 | 0.027 | 0.42 | 0.625 |
| H3 dACC | 0.013 | 0.017 | −0.03 [−0.53, 0.47] | −0.29 | 0.775 | 0.775 | 0.770 | 3.90 | 0.032 |
| H3 DLPFC | 0.117 | 0.078 | 0.27 [−0.23, 0.77] | 1.04 | 0.305 | 0.381 | 0.309 | 2.37 | 0.183 |
| H3 mPFC | 0.304 | 0.208 | 0.76 [0.24, 1.27] | 3.05 | 0.003 | 0.017 | 0.003 | 0.09 | 0.846 |
| H3 PCC | 0.314 | 0.237 | 0.56 [0.06, 1.07] | 2.30 | 0.025 | 0.045 | 0.025 | 0.47 | 0.602 |
| H4a caudate–SMN_B$^{\dagger}$ | −0.045 | −0.004 | −0.33 [−0.83, 0.18] | −1.36 | 0.911 | 0.963 | 0.912 | 8.17 | 0.246 |
| H4b putamen–SMN_B$^{\dagger}$ | 0.171 | 0.170 | 0.01 [−0.49, 0.51] | 0.06 | 0.475 | 0.963 | 0.486 | 3.83 | 0.027 |
| H4c thalamus–SMN_B | 0.087 | 0.086 | 0.01 [−0.49, 0.50] | 0.05 | 0.963 | 0.963 | 0.962 | 3.91 | 0.026 |
| *Power 264* | | | | | | | | | |
| H3 amygdala | 0.184 | 0.131 | 0.58 [0.07, 1.09] | 2.27 | 0.027 | 0.112 | 0.027 | 0.42 | 0.625 |
| H3 dACC | 0.027 | 0.034 | −0.05 [−0.55, 0.45] | −0.33 | 0.744 | 0.744 | 0.739 | 3.85 | 0.039 |
| H3 DLPFC | 0.156 | 0.123 | 0.26 [−0.24, 0.76] | 0.97 | 0.338 | 0.423 | 0.344 | 2.48 | 0.170 |
| H3 mPFC | 0.343 | 0.276 | 0.46 [−0.04, 0.97] | 1.86 | 0.067 | 0.112 | 0.067 | 0.93 | 0.442 |
| H3 PCC | 0.292 | 0.226 | 0.49 [−0.02, 0.99] | 1.98 | 0.053 | 0.112 | 0.055 | 0.81 | 0.478 |
| H4a caudate–SMN_B$^{\dagger}$ | −0.013 | −0.005 | −0.07 [−0.57, 0.43] | −0.34 | 0.632 | 0.685 | 0.632 | 4.79 | 0.047 |
| H4b putamen–SMN_B$^{\dagger}$ | 0.136 | 0.120 | 0.16 [−0.34, 0.66] | 0.63 | 0.266 | 0.685 | 0.277 | 2.31 | 0.088 |
| H4c thalamus–SMN_B | 0.071 | 0.060 | 0.09 [−0.41, 0.59] | 0.41 | 0.685 | 0.685 | 0.692 | 3.71 | 0.053 |

**TABLE S14.** Registered check for influential observations ($N = 64$). For each confirmatory outcome, the largest internally studentised residual of the ANCOVA (group, age, sex, mean FD) and the participant it belongs to; flagged: participants with $|z| > 3.5$, who would have been removed and the test rerun. No participant was flagged for any outcome.

| Test | Largest $z$ | Participant | Flagged |
|---|---|---|---|
| H1a within-DN_A | 2.32 | sub-47 | 0 |
| H1b mPFC–PCC | 2.70 | sub-62 | 0 |
| H2a DMN–CON | 2.79 | sub-38 | 0 |
| H2b DMN–SN | 3.25 | sub-21 | 0 |
| H3 amygdala | −2.74 | sub-19 | 0 |
| H3 dACC | −2.43 | sub-66 | 0 |
| H3 DLPFC | 2.55 | sub-39 | 0 |
| H3 mPFC | 2.48 | sub-21 | 0 |
| H3 PCC | −2.22 | sub-28 | 0 |
| H4a caudate–SMN_B$^{\dagger}$ | 2.76 | sub-39 | 0 |
| H4b putamen–SMN_B$^{\dagger}$ | 2.82 | sub-15 | 0 |
| H4c thalamus–SMN_B | −2.59 | sub-50 | 0 |

### S8. EXPLORATORY ANALYSES

The registered exploratory analyses E1–E6 used the primary cohort ($N = 64$; 32 users in E3) and, for group comparisons, the confirmatory model; FDR was applied within each analysis and not across them, and none of the results is a confirmatory test.

**TABLE S15.** E1–E2, graph measures (Schaefer 200). Primary: weighted graph of positive Fisher-$z$ edges (negative edges and the diagonal set to zero); sensitivity: the same graph thresholded to the strongest 10% of edges. Modularity $Q$ of the consensus partition of 100 Louvain runs; global efficiency with edge lengths $1/w$; mean node strength; participation coefficient over the a priori 17-network partition, averaged over all nodes (E1) or over the DN_A parcels and the Default A, B and C parcels (E2). FDR over the four E1 measures and over the two E2 measures, within each graph. Columns as in Table S6.

| | $M$ | | | | | | | | |
|---|---|---|---|---|---|---|---|---|---|
| Measure | users | non-users | $d$ [95% CI] | $t$ | $p$ | $p_{\mathrm{FDR}}$ | $p_{\mathrm{perm}}$ | $\mathrm{BF}_{01}$ | TOST $p$ |
| *Weighted graph of positive edges (primary)* | | | | | | | | | |
| Modularity $Q$ | 0.288 | 0.277 | 0.23 [−0.27, 0.73] | 1.28 | 0.204 | 0.817 | 0.203 | 2.71 | 0.145 |
| Global efficiency | 0.310 | 0.304 | 0.17 [−0.33, 0.67] | 0.47 | 0.639 | 0.852 | 0.640 | 3.23 | 0.095 |
| Mean strength | 37.055 | 35.556 | 0.18 [−0.32, 0.68] | 0.50 | 0.617 | 0.852 | 0.622 | 3.18 | 0.100 |
| Participation (all nodes) | 0.879 | 0.878 | 0.08 [−0.42, 0.58] | 0.07 | 0.944 | 0.944 | 0.942 | 3.75 | 0.049 |
| Participation, DN_A | 0.873 | 0.867 | 0.31 [−0.20, 0.81] | 1.13 | 0.262 | 0.348 | 0.255 | 2.07 | 0.222 |
| Participation, Default A/B/C | 0.873 | 0.868 | 0.27 [−0.24, 0.77] | 0.95 | 0.348 | 0.348 | 0.343 | 2.43 | 0.176 |
| *10% density* | | | | | | | | | |
| Modularity $Q$ | 0.540 | 0.528 | 0.23 [−0.27, 0.73] | 1.16 | 0.251 | 0.708 | 0.248 | 2.74 | 0.141 |
| Global efficiency | 0.281 | 0.276 | 0.19 [−0.31, 0.69] | 0.60 | 0.549 | 0.708 | 0.544 | 3.06 | 0.110 |
| Mean strength | 13.822 | 13.609 | 0.14 [−0.36, 0.64] | 0.38 | 0.708 | 0.708 | 0.713 | 3.40 | 0.080 |
| Participation (all nodes) | 0.660 | 0.654 | 0.22 [−0.28, 0.72] | 0.82 | 0.415 | 0.708 | 0.409 | 2.83 | 0.133 |
| Participation, DN_A | 0.690 | 0.661 | 0.38 [−0.12, 0.89] | 1.69 | 0.097 | 0.097 | 0.093 | 1.47 | 0.319 |
| Participation, Default A/B/C | 0.681 | 0.653 | 0.40 [−0.10, 0.91] | 1.72 | 0.090 | 0.097 | 0.085 | 1.32 | 0.349 |

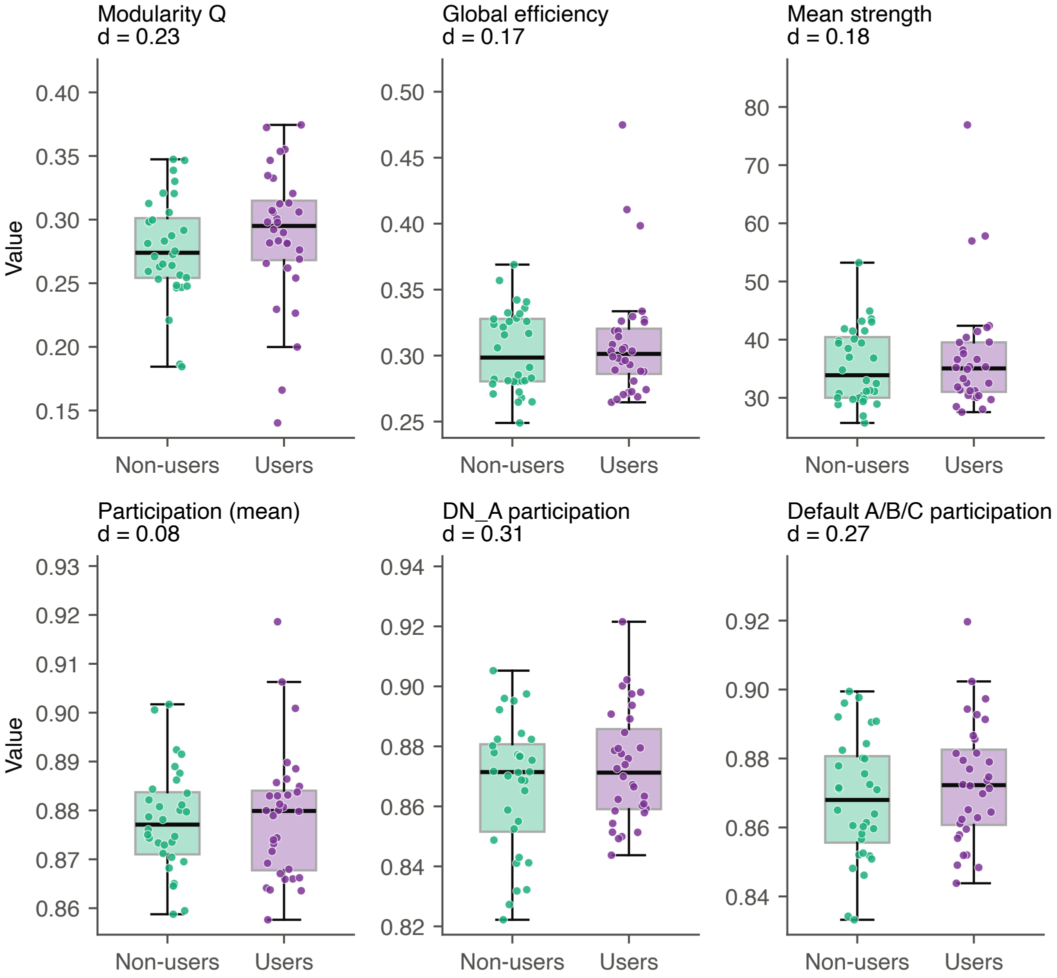


**FIGURE S8.** E1–E2, graph measures of the primary weighted positive graph by group. Plots as in Fig. S2; statistics in Table S15.

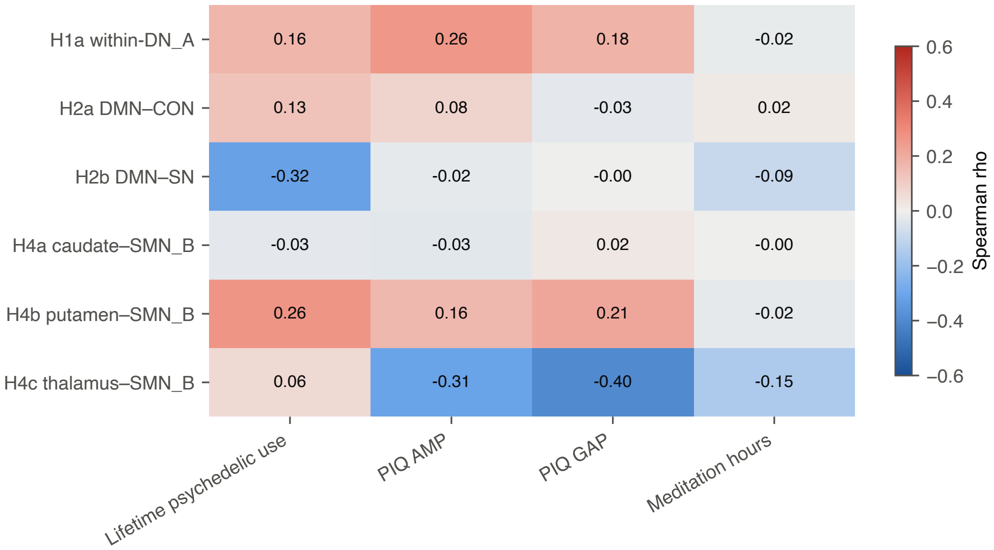


**FIGURE S9.** E3, Spearman correlations between the registered connectivity indices and behaviour within users ($N = 32$); values in Table S16. No correlation survives FDR correction.

**TABLE S16.** E3, associations between connectivity and behaviour within users ($N = 32$). Connectivity indices: the registered H1a, H2a, H2b, H4a, H4b and H4c outcomes. Behaviour: lifetime number of psychedelic experiences, the avoidance and maladaptive patterns (AMP) and goals and adaptive patterns (GAP) scales of the Psychological Insight Questionnaire (PIQ), and lifetime meditation hours. $\rho$: Spearman correlation (registered); partial $\rho$: Spearman correlation controlling for age, sex and mean FD. FDR over all 24 pairs.

| | | Spearman | | | Partial Spearman | | |
|---|---|---|---|---|---|---|---|
| Connectivity | Behaviour | $\rho$ | $p$ | $p_{\mathrm{FDR}}$ | $\rho$ | $p$ | $p_{\mathrm{FDR}}$ |
| H1a within-DN_A | Lifetime psychedelic use | 0.16 | 0.369 | 0.972 | 0.22 | 0.258 | 0.688 |
| | PIQ AMP | 0.26 | 0.153 | 0.734 | 0.28 | 0.135 | 0.553 |
| | PIQ GAP | 0.18 | 0.334 | 0.972 | 0.27 | 0.156 | 0.553 |
| | Lifetime meditation (h) | −0.02 | 0.924 | 0.990 | −0.07 | 0.711 | 0.991 |
| H2a DMN–CON | Lifetime psychedelic use | 0.13 | 0.489 | 0.990 | 0.19 | 0.318 | 0.693 |
| | PIQ AMP | 0.08 | 0.670 | 0.990 | 0.03 | 0.884 | 0.991 |
| | PIQ GAP | −0.03 | 0.881 | 0.990 | −0.01 | 0.973 | 0.991 |
| | Lifetime meditation (h) | 0.02 | 0.928 | 0.990 | 0.02 | 0.920 | 0.991 |
| H2b DMN–SN | Lifetime psychedelic use | −0.32 | 0.076 | 0.649 | −0.30 | 0.117 | 0.553 |
| | PIQ AMP | −0.02 | 0.917 | 0.990 | −0.08 | 0.662 | 0.991 |
| | PIQ GAP | 0.00 | 0.987 | 0.990 | −0.04 | 0.842 | 0.991 |
| | Lifetime meditation (h) | −0.09 | 0.613 | 0.990 | 0.02 | 0.913 | 0.991 |
| H4a caudate–SMN_B | Lifetime psychedelic use | −0.03 | 0.892 | 0.990 | 0.00 | 0.991 | 0.991 |
| | PIQ AMP | −0.03 | 0.862 | 0.990 | −0.08 | 0.689 | 0.991 |
| | PIQ GAP | 0.02 | 0.917 | 0.990 | 0.02 | 0.920 | 0.991 |
| | Lifetime meditation (h) | 0.00 | 0.990 | 0.990 | −0.01 | 0.952 | 0.991 |
| H4b putamen–SMN_B | Lifetime psychedelic use | 0.26 | 0.145 | 0.734 | 0.26 | 0.176 | 0.553 |
| | PIQ AMP | 0.16 | 0.376 | 0.972 | 0.19 | 0.317 | 0.693 |
| | PIQ GAP | 0.21 | 0.238 | 0.952 | 0.25 | 0.184 | 0.553 |
| | Lifetime meditation (h) | −0.02 | 0.917 | 0.990 | −0.08 | 0.699 | 0.991 |
| H4c thalamus–SMN_B | Lifetime psychedelic use | 0.06 | 0.739 | 0.990 | 0.16 | 0.412 | 0.823 |
| | PIQ AMP | −0.31 | 0.081 | 0.649 | −0.46 | 0.012 | 0.289 |
| | PIQ GAP | −0.40 | 0.025 | 0.598 | −0.41 | 0.028 | 0.337 |
| | Lifetime meditation (h) | −0.15 | 0.405 | 0.972 | −0.28 | 0.145 | 0.553 |

**TABLE S17.** E4, associations between connectivity and behaviour in the full sample ($N = 64$). Lifetime psychedelic experiences are zero for every non-user, so this correlation combines the group difference with any dose-dependence among users. Columns as in Table S16; FDR over all 12 pairs.

| | | Spearman | | | Partial Spearman | | |
|---|---|---|---|---|---|---|---|
| Connectivity | Behaviour | $\rho$ | $p$ | $p_{\mathrm{FDR}}$ | $\rho$ | $p$ | $p_{\mathrm{FDR}}$ |
| H1a within-DN_A | Lifetime psychedelic use | 0.20 | 0.116 | 0.852 | 0.19 | 0.134 | 0.758 |
| | Lifetime meditation (h) | 0.00 | 0.995 | 0.995 | −0.04 | 0.774 | 0.863 |
| H2a DMN–CON | Lifetime psychedelic use | 0.18 | 0.151 | 0.852 | 0.18 | 0.173 | 0.758 |
| | Lifetime meditation (h) | 0.00 | 0.978 | 0.995 | −0.04 | 0.778 | 0.863 |
| H2b DMN–SN | Lifetime psychedelic use | −0.03 | 0.838 | 0.995 | −0.02 | 0.863 | 0.863 |
| | Lifetime meditation (h) | −0.11 | 0.403 | 0.967 | −0.11 | 0.412 | 0.863 |
| H4a caudate–SMN_B | Lifetime psychedelic use | −0.16 | 0.218 | 0.852 | −0.17 | 0.190 | 0.758 |
| | Lifetime meditation (h) | 0.05 | 0.675 | 0.995 | 0.03 | 0.793 | 0.863 |
| H4b putamen–SMN_B | Lifetime psychedelic use | 0.14 | 0.284 | 0.852 | 0.13 | 0.316 | 0.863 |
| | Lifetime meditation (h) | −0.05 | 0.703 | 0.995 | −0.06 | 0.630 | 0.863 |
| H4c thalamus–SMN_B | Lifetime psychedelic use | 0.05 | 0.722 | 0.995 | 0.03 | 0.818 | 0.863 |
| | Lifetime meditation (h) | −0.01 | 0.949 | 0.995 | −0.05 | 0.725 | 0.863 |

**TABLE S18.** E3–E4 with the connectivity indices that the analysis plan lists and the registered list omits (per analysis plan, not in the registered list): H1b, the five H3 seeds (each seed's mean connectivity with its target set, the outcome tested in Table S5) and the E5 mean of the three a priori pairs. Behaviour and columns as in Tables S16 and S17, except that the full sample omits lifetime psychedelic use, which is zero for every non-user and is tested for dose-dependence within users; FDR over the 28 pairs within users and over the 7 pairs in the full sample, separately from the registered E3 and E4.

| | | Spearman | | | Partial Spearman | | |
|---|---|---|---|---|---|---|---|
| Connectivity | Behaviour | $\rho$ | $p$ | $p_{\mathrm{FDR}}$ | $\rho$ | $p$ | $p_{\mathrm{FDR}}$ |
| *Within users ($N = 32$)* | | | | | | | |
| H1b mPFC–PCC | Lifetime psychedelic use | 0.18 | 0.322 | 0.790 | 0.23 | 0.239 | 0.747 |
| | PIQ AMP | −0.13 | 0.493 | 0.790 | −0.11 | 0.559 | 0.783 |
| | PIQ GAP | −0.27 | 0.139 | 0.790 | −0.22 | 0.248 | 0.747 |
| | Lifetime meditation (h) | −0.21 | 0.240 | 0.790 | −0.27 | 0.161 | 0.747 |
| H3 amygdala | Lifetime psychedelic use | 0.09 | 0.624 | 0.832 | 0.16 | 0.397 | 0.747 |
| | PIQ AMP | −0.11 | 0.564 | 0.790 | −0.17 | 0.377 | 0.747 |
| | PIQ GAP | 0.11 | 0.556 | 0.790 | 0.10 | 0.590 | 0.787 |
| | Lifetime meditation (h) | 0.00 | 0.985 | 0.992 | 0.14 | 0.465 | 0.747 |
| H3 dACC | Lifetime psychedelic use | −0.25 | 0.172 | 0.790 | −0.24 | 0.204 | 0.747 |
| | PIQ AMP | 0.15 | 0.426 | 0.790 | 0.14 | 0.473 | 0.747 |
| | PIQ GAP | 0.17 | 0.342 | 0.790 | 0.16 | 0.417 | 0.747 |
| | Lifetime meditation (h) | 0.13 | 0.471 | 0.790 | 0.20 | 0.305 | 0.747 |
| H3 DLPFC | Lifetime psychedelic use | 0.18 | 0.312 | 0.790 | 0.22 | 0.245 | 0.747 |
| | PIQ AMP | 0.11 | 0.552 | 0.790 | 0.05 | 0.777 | 0.837 |
| | PIQ GAP | 0.20 | 0.276 | 0.790 | 0.21 | 0.270 | 0.747 |
| | Lifetime meditation (h) | 0.31 | 0.088 | 0.790 | 0.31 | 0.097 | 0.747 |
| H3 mPFC | Lifetime psychedelic use | 0.26 | 0.156 | 0.790 | 0.32 | 0.090 | 0.747 |
| | PIQ AMP | 0.07 | 0.694 | 0.883 | 0.06 | 0.754 | 0.837 |
| | PIQ GAP | 0.12 | 0.518 | 0.790 | 0.15 | 0.435 | 0.747 |
| | Lifetime meditation (h) | −0.05 | 0.783 | 0.953 | −0.01 | 0.978 | 0.978 |
| H3 PCC | Lifetime psychedelic use | 0.22 | 0.221 | 0.790 | 0.30 | 0.112 | 0.747 |
| | PIQ AMP | −0.03 | 0.859 | 0.992 | −0.06 | 0.749 | 0.837 |
| | PIQ GAP | 0.01 | 0.978 | 0.992 | 0.07 | 0.710 | 0.837 |
| | Lifetime meditation (h) | −0.01 | 0.940 | 0.992 | −0.04 | 0.817 | 0.848 |
| E5 mean of three pairs | Lifetime psychedelic use | 0.17 | 0.342 | 0.790 | 0.23 | 0.233 | 0.747 |
| | PIQ AMP | 0.00 | 0.992 | 0.992 | −0.07 | 0.720 | 0.837 |
| | PIQ GAP | 0.12 | 0.511 | 0.790 | 0.14 | 0.480 | 0.747 |
| | Lifetime meditation (h) | 0.12 | 0.516 | 0.790 | 0.13 | 0.516 | 0.760 |
| *Full sample ($N = 64$)* | | | | | | | |
| H1b mPFC–PCC | Lifetime meditation (h) | −0.09 | 0.468 | 0.888 | −0.12 | 0.350 | 0.834 |
| H3 amygdala | Lifetime meditation (h) | −0.02 | 0.888 | 0.888 | −0.01 | 0.945 | 0.945 |
| H3 dACC | Lifetime meditation (h) | −0.03 | 0.827 | 0.888 | −0.02 | 0.854 | 0.945 |
| H3 DLPFC | Lifetime meditation (h) | 0.17 | 0.178 | 0.888 | 0.15 | 0.249 | 0.834 |
| H3 mPFC | Lifetime meditation (h) | 0.05 | 0.721 | 0.888 | 0.04 | 0.764 | 0.945 |
| H3 PCC | Lifetime meditation (h) | 0.05 | 0.710 | 0.888 | 0.03 | 0.839 | 0.945 |
| E5 mean of three pairs | Lifetime meditation (h) | 0.13 | 0.305 | 0.888 | 0.12 | 0.358 | 0.834 |

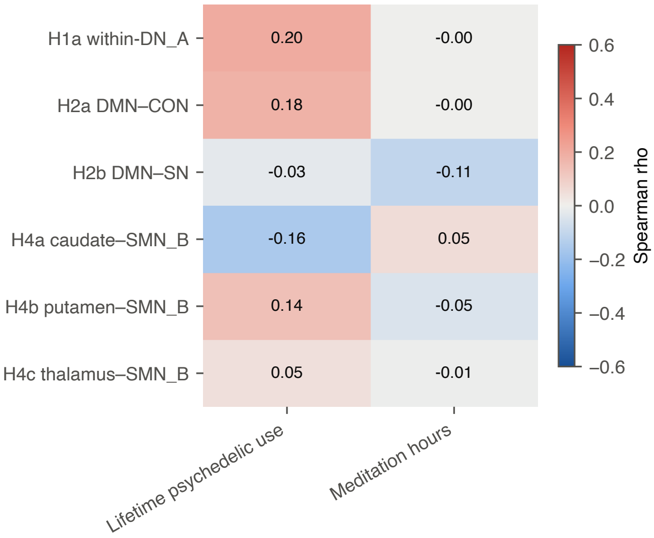


**FIGURE S10.** E4, Spearman correlations between the registered connectivity indices and behaviour in the full sample ($N = 64$); values in Table S17. No correlation survives FDR correction.

**TABLE S19.** Emotional reactivity and the H3 seeds (added analysis, in neither the registration nor the analysis plan): positive and negative reactivity scores of the Perth Emotional Reactivity Scale, short form (PERS-S; Preece et al., 2019; maximum 45 each), collected in the same survey (Orłowski et al., 2026), against the five H3 seeds. In the full sample, group is not a covariate, as in E4, so a correlation there can partly reflect a group difference in both variables (PERS-S by group in Table 1 of the main text). Columns as in Table S16; FDR over the 10 pairs of each sample.

| | | Spearman | | | Partial Spearman | | |
|---|---|---|---|---|---|---|---|
| Connectivity | Behaviour | $\rho$ | $p$ | $p_{\mathrm{FDR}}$ | $\rho$ | $p$ | $p_{\mathrm{FDR}}$ |
| *Within users ($N = 32$)* | | | | | | | |
| H3 amygdala | PERS-S positive | 0.27 | 0.142 | 0.712 | 0.34 | 0.074 | 0.426 |
| | PERS-S negative | 0.08 | 0.658 | 0.839 | 0.00 | 0.990 | 0.990 |
| H3 dACC | PERS-S positive | 0.01 | 0.945 | 0.945 | 0.03 | 0.859 | 0.990 |
| | PERS-S negative | 0.13 | 0.488 | 0.830 | 0.10 | 0.617 | 0.882 |
| H3 DLPFC | PERS-S positive | 0.18 | 0.322 | 0.830 | 0.22 | 0.261 | 0.870 |
| | PERS-S negative | −0.08 | 0.671 | 0.839 | −0.02 | 0.916 | 0.990 |
| H3 mPFC | PERS-S positive | 0.31 | 0.090 | 0.712 | 0.33 | 0.085 | 0.426 |
| | PERS-S negative | −0.05 | 0.779 | 0.865 | −0.10 | 0.610 | 0.882 |
| H3 PCC | PERS-S positive | 0.14 | 0.437 | 0.830 | 0.12 | 0.521 | 0.882 |
| | PERS-S negative | −0.12 | 0.498 | 0.830 | −0.12 | 0.550 | 0.882 |
| *Full sample ($N = 64$)* | | | | | | | |
| H3 amygdala | PERS-S positive | 0.12 | 0.347 | 0.976 | 0.15 | 0.240 | 0.936 |
| | PERS-S negative | −0.01 | 0.933 | 0.976 | −0.05 | 0.714 | 0.936 |
| H3 dACC | PERS-S positive | 0.00 | 0.976 | 0.976 | 0.02 | 0.900 | 0.936 |
| | PERS-S negative | −0.03 | 0.844 | 0.976 | −0.01 | 0.936 | 0.936 |
| H3 DLPFC | PERS-S positive | −0.01 | 0.940 | 0.976 | 0.03 | 0.804 | 0.936 |
| | PERS-S negative | 0.02 | 0.857 | 0.976 | 0.09 | 0.492 | 0.936 |
| H3 mPFC | PERS-S positive | 0.18 | 0.164 | 0.976 | 0.22 | 0.093 | 0.932 |
| | PERS-S negative | −0.06 | 0.649 | 0.976 | −0.06 | 0.648 | 0.936 |
| H3 PCC | PERS-S positive | 0.08 | 0.528 | 0.976 | 0.13 | 0.304 | 0.936 |
| | PERS-S negative | −0.11 | 0.395 | 0.976 | −0.08 | 0.565 | 0.936 |

**TABLE S20.** E5, transmodal–unimodal connectivity: the network pairs in which Girn et al. (2026) found the acute increase (17-network labels of the Schaefer 200 atlas; DN_A, default A; FPN_A, control A; VIS_B, peripheral visual; SMN_B, somatomotor B). Primary outcome: the mean of the three pairs. Broad sets: the default and control subnetworks (DN_A, DN_B, FPN_A, FPN_B) against the visual and somatomotor subnetworks (VIS_A, VIS_B, SMN_A, SMN_B), with and without the dorsal attention subnetworks on the unimodal side. Columns as in Table S6.

| | $M$ | | | | | | | | |
|---|---|---|---|---|---|---|---|---|---|
| Outcome | users | non-users | $d$ [95% CI] | $t$ | $p$ | $p_{\mathrm{FDR}}$ | $p_{\mathrm{perm}}$ | $\mathrm{BF}_{01}$ | TOST $p$ |
| *Primary outcome* | | | | | | | | | |
| Mean of the three pairs | 0.025 | 0.017 | 0.11 [−0.39, 0.61] | 0.30 | 0.769 | 0.769 | 0.773 | 3.58 | 0.064 |
| *Pairs (one FDR family)* | | | | | | | | | |
| DN_A–VIS_B | 0.072 | 0.056 | 0.13 [−0.37, 0.63] | 0.46 | 0.649 | 0.649 | 0.645 | 3.47 | 0.074 |
| DN_A–SMN_B | −0.038 | −0.059 | 0.19 [−0.32, 0.69] | 0.65 | 0.520 | 0.649 | 0.523 | 3.10 | 0.106 |
| FPN_A–SMN_B | 0.042 | 0.053 | −0.11 [−0.61, 0.39] | −0.67 | 0.504 | 0.649 | 0.506 | 3.60 | 0.062 |
| *Broad sets (one FDR family)* | | | | | | | | | |
| Transmodal × unimodal | 0.016 | 0.008 | 0.12 [−0.38, 0.62] | 0.25 | 0.801 | 0.979 | 0.797 | 3.56 | 0.066 |
| Transmodal × unimodal + DAN | 0.019 | 0.014 | 0.07 [−0.43, 0.57] | 0.03 | 0.979 | 0.979 | 0.978 | 3.78 | 0.046 |

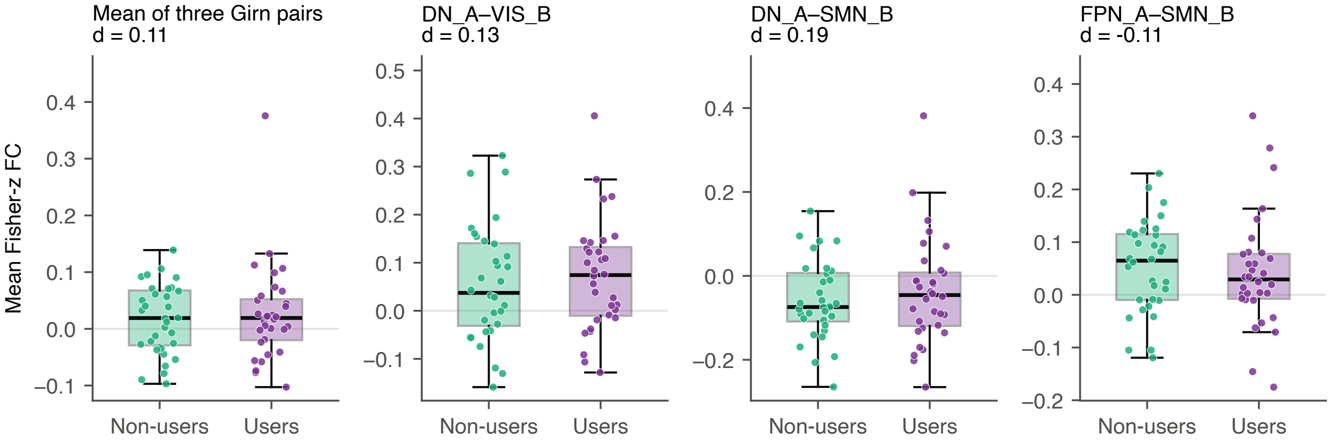


**FIGURE S11.** E5, transmodal–unimodal connectivity by group: the mean of the three pairs and each pair (mean Fisher-$z$ connectivity over all parcel pairs between the two networks). Plots as in Fig. S2; statistics in Table S20.

**TABLE S21.** E6, connectivity of ventral (vTHA) and dorsal (dTHA) thalamic nuclei with SMN_B, computed as H4c. Registered atlas (Saranathan et al., 2021): vTHA = VA, VLa, VLP, VPL; dTHA = AV, MD, pulvinar. Added analysis: the corresponding groups of the Tian S3 parcellation (Tian et al., 2020), as used by Girn et al. (2026). FDR over the two nucleus groups within each atlas; two-tailed. Columns as in Table S6.

| | $M$ | | | | | | | | |
|---|---|---|---|---|---|---|---|---|---|
| Outcome | users | non-users | $d$ [95% CI] | $t$ | $p$ | $p_{\mathrm{FDR}}$ | $p_{\mathrm{perm}}$ | $\mathrm{BF}_{01}$ | TOST $p$ |
| *Saranathan et al. (2021), as registered* | | | | | | | | | |
| vTHA–SMN_B | 0.011 | 0.046 | −0.18 [−0.68, 0.33] | −0.62 | 0.537 | 0.887 | 0.536 | 3.18 | 0.099 |
| dTHA–SMN_B | 0.126 | 0.121 | 0.03 [−0.47, 0.53] | 0.14 | 0.887 | 0.887 | 0.885 | 3.89 | 0.033 |
| *Tian et al. (2020), S3* | | | | | | | | | |
| vTHA–SMN_B | 0.063 | 0.082 | −0.10 [−0.60, 0.40] | −0.32 | 0.747 | 0.969 | 0.754 | 3.66 | 0.057 |
| dTHA–SMN_B | 0.095 | 0.094 | 0.01 [−0.49, 0.51] | −0.04 | 0.969 | 0.969 | 0.969 | 3.91 | 0.027 |

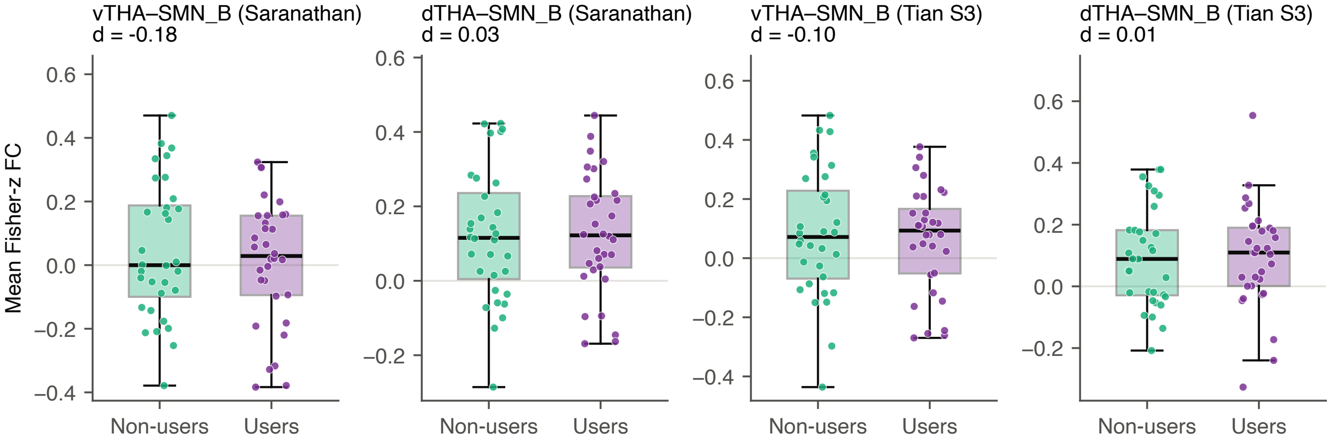


**FIGURE S12.** E6, thalamic nuclei to SMN_B by group, in the Saranathan atlas (left) and the Tian S3 parcellation (right). Plots as in Fig. S2; statistics in Table S21.

### S9. REPORTING CHECKLIST

**TABLE S22.** Where the reporting items of the COBIDAS recommendations for MRI (Nichols et al., 2017) that apply to this study are reported, by the seven domains of the COBIDAS MRI report. Main: sections, tables and figures of the main text; S: this Supplementary Information.

| Domain | Item | Reported in |
| --- | --- | --- |
| Experimental design | Design: cross-sectional, two groups, one 10-minute resting-state run | Main, Methods (Preregistration; MRI acquisition and preprocessing) |
| | Participants: recruitment, inclusion and exclusion criteria, matching, exclusions by the original team, ethics | Main, Methods (Participants) |
| | Sample characteristics by group | Main, Table I; Table S3 |
| | Sample size and power | Main, Methods (Statistical analysis) |
| | Resting-state instructions (eyes open or closed) | Main, Methods (MRI acquisition and preprocessing): eyes closed |
| Acquisition | Scanner, head coil, anatomical and functional sequences (voxel size, TR, TE, flip angle, slices, multiband and GRAPPA factors, phase encoding, field-map acquisition) | Main, Methods (MRI acquisition and preprocessing) |
| Preprocessing | Software and versions (fMRIPrep, nilearn, SciPy, statsmodels, pingouin, bctpy) | Main, Methods (MRI acquisition and preprocessing; Statistical analysis) |
| | Steps and their order; template space and resolution; confound model; filtering; no global signal regression; smoothing | Main, Methods (MRI acquisition and preprocessing) |
| | Motion quality control and exclusions along the registered path | Main, Methods; Table S4, Fig. S1 |
| | Implementation choices the registered text left open | Table S1 |
| Statistical modelling and inference | Parcellations, networks, seeds and targets; template space of the atlases | Main, Methods (Functional connectivity), Fig. 1; Tables S2 and S12 |
| | Connectivity measure (Pearson correlation, Fisher $z$) and outcome definitions | Main, Methods (Functional connectivity) |
| | Group model, covariates, tails, permutation scheme, effect sizes, Bayes factors, equivalence tests | Main, Methods (Statistical analysis) |
| | Multiple comparisons: FDR families; TFCE for the whole-brain maps | Main, Methods (Statistical analysis); Table S8 |
| | Sensitivity and robustness analyses | Main, Methods (Statistical analysis); Tables S9 to S14 |
| | Exploratory analyses | Main, Methods (Exploratory analyses); Tables S15 to S21 |
| Results | Every confirmatory test with effect size, confidence interval, corrected and uncorrected $p$, Bayes factor and equivalence test, whatever its outcome | Main, Table II, Figs. 2 and 3; Tables S5 and S7 |
| | Alternative specifications | Table S6 |
| | Whole-brain maps: thresholds, peaks and their coordinates | Fig. S6, Table S8 |
| Data sharing | Code, decision record and software environment | Main, Data and code availability |
| | Images and derived data | Main, Data and code availability: images on request, derivatives and group maps in a public repository |
| Reproducibility | Preregistration (OSF 28mjc) and its relation to the original registration (OSF CQUJR) | Main, Methods (Preregistration) |
| | Deviations from the preregistration | Main, Table III |
| | Commands that regenerate every table and figure from the preprocessed data | Main, Data and code availability |

Blondel, V. D., Guillaume, J.-L., Lambiotte, R., & Lefebvre, E. (2008). Fast unfolding of communities in large networks. *Journal of Statistical Mechanics: Theory and Experiment*, *2008*(10), P10008. https://doi.org/10.1088/1742-5468/2008/10/P10008

Ciric, R., Thompson, W. H., Lorenz, R., Goncalves, M., MacNicol, E. E., Markiewicz, C. J., Halchenko, Y. O., Ghosh, S. S., Gorgolewski, K. J., Poldrack, R. A., & Esteban, O. (2022). TemplateFlow: FAIR-sharing of multi-scale, multi-species brain models. *Nature Methods*, *19*(12), 1568–1571. https://doi.org/10.1038/s41592-022-01681-2

Girn, M., Doss, M. K., Roseman, L., Preller, K. H., Palhano-Fontes, F., Pasquini, L., Barrett, F. S., Mallaroni, P., Mason, N. L., Timmermann, C., McCulloch, D. E., Fisher, P. M., Winston, B. S., Moujaes, F., Muller, F., Liechti, M. E., Vollenweider, F. X., Ramaekers, J. G., Kuypers, K., … Bzdok, D. (2026). An international mega-analysis of psychedelic drug effects on brain circuit function. *Nature Medicine*, *32*(4), 1543–1554. https://doi.org/10.1038/s41591-026-04287-9

Lakens, D. (2017). Equivalence tests: A practical primer for t tests, correlations, and meta-analyses. *Social Psychological and Personality Science*, *8*(4), 355–362. https://doi.org/10.1177/1948550617697177

Lancichinetti, A., & Fortunato, S. (2012). Consensus clustering in complex networks. *Scientific Reports*, *2*(1), 336. https://doi.org/10.1038/srep00336

Morey, R. D., & Wagenmakers, E.-J. (2014). Simple relation between bayesian order-restricted and point-null hypothesis tests. *Statistics & Probability Letters*, *92*, 121–124. https://doi.org/10.1016/j.spl.2014.05.010

Nichols, T. E., Das, S., Eickhoff, S. B., Evans, A. C., Glatard, T., Hanke, M., Kriegeskorte, N., Milham, M. P., Poldrack, R. A., Poline, J.-B., Proal, E., Thirion, B., Van Essen, D. C., White, T., & Yeo, B. T. T. (2017). Best practices in data analysis and sharing in neuroimaging using MRI. *Nature Neuroscience*, *20*(3), 299–303. https://doi.org/10.1038/nn.4500

Orłowski, P., Domagalik, A., & Bola, M. (2026). Investigating emotional reactivity in experienced users of psychedelics: A cross-sectional fMRI study. *Human Brain Mapping*, *47*(5), e70522. https://doi.org/10.1002/hbm.70522

Power, J. D., Cohen, A. L., Nelson, S. M., Wig, G. S., Barnes, K. A., Church, J. A., Vogel, A. C., Laumann, T. O., Miezin, F. M., Schlaggar, B. L., & Petersen, S. E. (2011). Functional network organization of the human brain. *Neuron*, *72*(4), 665–678. https://doi.org/10.1016/j.neuron.2011.09.006

Preece, D., Becerra, R., & Campitelli, G. (2019). Assessing emotional reactivity: Psychometric properties of the Perth Emotional Reactivity Scale and the development of a short form. *Journal of Personality Assessment*, *101*(6), 589–597. https://doi.org/10.1080/00223891.2018.1465430

Rouder, J. N., Speckman, P. L., Sun, D., Morey, R. D., & Iverson, G. (2009). Bayesian t tests for accepting and rejecting the null hypothesis. *Psychonomic Bulletin & Review*, *16*(2), 225–237. https://doi.org/10.3758/PBR.16.2.225

Rubinov, M., & Sporns, O. (2010). Complex network measures of brain connectivity: Uses and interpretations. *NeuroImage*, *52*(3), 1059–1069. https://doi.org/10.1016/j.neuroimage.2009.10.003

Saranathan, M., Iglehart, C., Monti, M., Tourdias, T., & Rutt, B. (2021). In vivo high-resolution structural MRI-based atlas of human thalamic nuclei. *Scientific Data*, *8*(1), 275. https://doi.org/10.1038/s41597-021-01062-y

Tian, Y., Margulies, D. S., Breakspear, M., & Zalesky, A. (2020). Topographic organization of the human subcortex unveiled with functional connectivity gradients. *Nature Neuroscience*, *23*(11), 1421–1432. https://doi.org/10.1038/s41593-020-00711-6
